# Passive transfer of three engineered HIV broadly neutralizing antibodies in non-human primates protects against repeated high-dose mixed virus challenges

**DOI:** 10.64898/2026.12.18.775325

**Authors:** Romy Rouzeau, Esther R. Chin, Thamyres Silva de Assis, Lara Shahin, Troy Sincomb, Iszac Burton, Hui Li, Elena E. Giorgi, Ben Murrell, Katie McKenney, Jesse Connell, Ann Hessell, Amarendra Pegu, Nicole Doria-Rose, Eva G. Rakasz, Elise Landais, Joseph G. Jardine, George M. Shaw, Devin Sok

## Abstract

The HVTN 703/HPTN 081 and HVTN 704/HPTN 085 trials reported that the passively administered HIV broadly neutralizing antibody (bnAb) VRC01 could protect against neutralization sensitive field isolates in a phase 2b study. A key question is to understand how effectively a combination of bnAbs might protect against more stringent benchmarks of HIV diversity such as different virus subtypes and swarms. Here, we performed a passive transfer and challenge study in NHPs using a combination of three bnAbs and repeated high-dose challenges of a mixture of three viral strains from different HIV-1 clades. We show that the antibody cocktail protects against repeat virus challenge and confirm that a PT80 ≥ 200 remains predictive of protection in this complex setting.

## INTRODUCTION

Despite decades of HIV prevention programs, HIV continues to infect millions of people each year — including over 100,000 children annually in sub-Saharan Africa. Closing the remaining prevention gaps could be accelerated through the availability of an efficacious vaccine as well as through the introduction of new prophylaxis modalities with distinct pharmacokinetic and tolerability profiles that can better serve populations for whom existing prevention products have proven inadequate (Grinsztejn et al., 2025).

HIV broadly neutralizing monoclonal antibodies (bnAbs) are promising candidates to meet this need, and the elicitation of such antibodies by rational vaccine design is also widely considered to be a critical component of an efficacious vaccine. BnAbs target relatively conserved epitopes on the HIV envelope glycoprotein (Env) and neutralize diverse HIV subtypes and strains. Several studies have shown that this *in vitro* neutralization activity correlates with *in vivo* protection in non-human primates (NHPs) (Pegu et al., 2019). The phase 2b Antibody Mediated Prevention (AMP) trials (HVTN 703/HPTN 081 and HVTN 704/HPTN 085) translated these findings into the first human efficacy test of passive bnAb immunization, administering the CD4-binding site (CD4bs) antibody VRC01 to individuals at high-risk for HIV acquisition across sub-Saharan Africa and the Americas (Corey et al., 2021). The result of this trial showed that VRC01 did not prevent overall HIV-1 acquisition in comparison to placebo. Despite this negative result, there was a promising signal: protection was observed against viruses that were neutralization-sensitive (defined as IC80≤1 µg/ml in the TZM-bl target cell assay) to VRC01 *in vitro*, with protective efficacy correlating directly with predicted serum neutralization titers (Corey et al., 2021)(Gilbert et al., 2022). These results suggest that passive immunization with HIV bnAbs has a viable pathway to become a product if the neutralization coverage is robust. One approach to achieve this coverage is to administer a cocktail of HIV bnAbs, ideally a combination of bnAbs that target non-competing epitopes on Env. Additionally, increasing the potency of these antibodies would also improve coverage by ensuring neutralization of isolates even at low serum titers. Such changes, as well as improved pharmacokinetic profiles *in vivo*, could help maintain the durability of protection.

Based on the AMP trial results, an essential step to derisk HIV bnAbs through clinical development is to demonstrate protective efficacy against prototype viruses that better reflect real world diversity — these include viruses from different clades representing geographic strain variation, virus swarms representing intra-host quasispecies diversity, and isolates with high replicative capacity representing different virus replication phenotypes. In addition to accounting for virus diversity, more data are also needed to assess the minimum serum titers required for an antibody cocktail to afford protection. Previous NHP studies have either utilized a single challenge with single or mixed SHIV isolate(s), or repeat low-dose virus challenges with a single SHIV isolate (Julg et al., 2017)(Xu et al., 2017).

We build on these previous studies by passively delivering a cocktail of 3 HIV bnAbs in rhesus macaques before repeatedly challenging with a high-dosed mixed SHIV challenge. The HIV bnAbs, namely ePGT121v1-LS, ePGDM1400v9-LS and VRC01.23-J1-LS target non-competing epitopes on HIV-1 Env and have been engineered for exceptional *in vitro* neutralization potency against cross-clade isolates. The mixed SHIV challenge stocks derive from three different virus clades and were passaged *in vitro* in human PBMCs or through Indian rhesus macaques. Overall, this study aims to evaluate the protective titers of bnAb combinations against mixed viral challenges in comparison to those of individual bnAbs against single sensitive viruses. The study also aims to measure the protective titer(s) of a bnAb combination in a context that better reflects the challenge of virus diversity in the field.

We find that a predicted serum neutralization titer of PT_80_ ≥ 200 — the biomarker that correlated with protection in the AMP trials — extends to bnAb combinations in this more complex setting. We further show that this PT_80_ can be calculated from the combination’s IC_80_ against the least potently neutralized virus in the panel, providing a tractable analytical framework for evaluating combination regimens. Together, these results establish the mechanistic and predictive foundation needed to advance multi-bnAb strategies into clinical development — strategies explicitly designed to achieve the neutralization coverage required to improve on the AMP trial results.

## RESULTS

### Engineered bnAbs neutralize historical and contemporary viruses with improved neutralization breadth and potency compared to parental Abs

Previous work has demonstrated that maximal coverage against HIV-1 clade C strains (the most prevalent HIV-1 subtype in Africa and India) can be best obtained via a combination of bnAbs targeting three HIV envelope (Env) epitopes: V2-glycan, V3-glycan, and CD4bs (Wagh et al., 2016)(Mkhize et al., 2023). Accordingly, this study utilizes enhanced versions of PGT121, PGDM1400 and VRC01, respectively targeting the N332 region, the V1/V2 apex and the CD4bs of HIV Env (Walker et al., 2011)((Sok et al., 2014)(Wu et al., 2010). PGT121 and PGDM1400 were engineered using yeast-display and directed evolution to create ePGT121v1 and ePGDM1400v9 (Fig S1) (Jardine J, inventor; Sok D, inventor. Engineered antibodies to hiv env. WO 2020023827A1. 2020 Jan 30). VRC01.23-J1 is an improved variant of VRC01 that was generated through structure-guided rational design (Wu et al., 2010)(Kwon et al., 2021)(Zalevsky et al., 2010a). All bnAbs used in this study (parental and engineered) were expressed with the “LS” mutations (M428L/N434S) in their Fc domains to improve their half-lives (Zalevsky et al., 2010b).

We compared the neutralization potency of the enhanced variants (ebnAbs) to their respective parent bnAbs via TZM-bl neutralization assay against three pseudovirus panels: 1) the historical 208 cross-clade virus panel (Fig. 1A, S2A), 2) a more contemporaneous 43 clade B virus panel from the AMP trials placebo arms (Fig. 1B, S2B), and 3) a 31 clade C virus panel derived from the AMP trial immunization arms (Fig. 1C, S2B)(Corey et al., 2021). All ebnAbs exhibited an improved geometric mean (geomean) IC_80_ compared to their parental counterpart across all three virus panels, except for ePGDM1400v9, which did not show improvement against the historical clades E, F, G, H, I and CRF. These improved potencies translate into improved breadth at a very stringent IC_80_ cut-off of 0.3 μg/mL, which is the serum neutralizing titer associated with 80% prevention efficacy (PE) in the active group in the AMP trials (Corey et al., 2021). Notably, the AMP-C strains from the immunization arms of the trials showed high neutralization resistance to VRC01 with 0% breadth below an IC_80_ cut-off of 0.3 μg/mL. At the same cut-off concentration, the engineered VRC01.23-J1 variant exhibited 68% neutralization breadth, while the combination of ePGT121v1, ePGDM1400v9 and VRC01.23-J1 theoretically affords more than 91% breadth against the 208 cross-clade virus panel, and 89% and 100% breadth against the AMP clade B and clade C viruses respectively.

**Figure 1:**
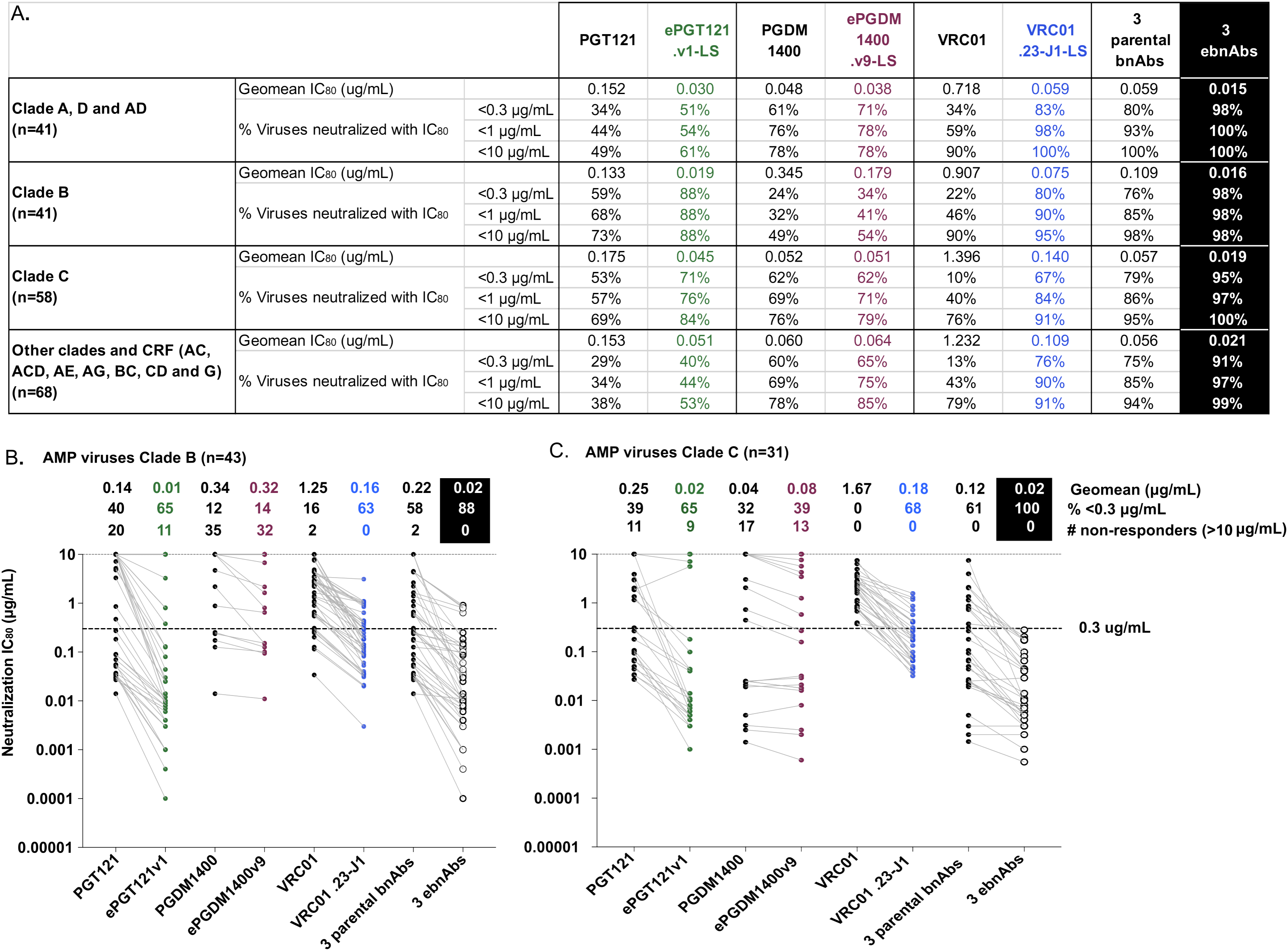
ebnAbs neutralization of historical and contemporary viruses with enhanced breadth and potency compared to parental bnAbs. **A:** Neutralization geomean IC_80_ and breadth below 0.3, 1 and 50 μg/mL for each parental, engineered and combination of Abs against a large cross-clade 208 virus panel, separated by clades or groups of clades. The green curves correspond to ePGT121v1-LS, pink to ePGDM1400v9-LS, blue to VRC01.23-J1-LS and black to the combination of the 3 ebnAbs. The combination IC_80_ are estimated from the lowest IC_80_ between the 3 ebnAbs belonging to the combination (not an additive model). **B-C:** Neutralization IC_80_ of three parental bnAbs alongside their engineered version, and their combination, against AMP viruses clade B (isolated from participants of the placebo arms, Fig. 1B) and clade C (from immunization arms, Fig. 1C). Geomean IC_80_ (of the positive responders, i.e. <10 μg/mL), percentage of breadth (considering a neutralization threshold of 0.3 μg/mL) and number of negative responders (>10 μg/mL) are indicated above for each Ab. The combination IC_80_ are estimated from the lowest IC_80_ between the 3 ebnAbs belonging to the combination (not an additive model).

Additional analyses were performed to compare the changes in sensitivity of the historical and contemporaneous (AMP) virus panels to the bnAbs and ebnAbs, per clade group (Fig. S2C). Except for ePGT121v1-LS, both ebnAbs and parental bnAbs exhibited lower neutralization potency against the recent Envs compared to the historic ones, though the difference was not always significant. Contemporaneous strains (Fig. S2, pink, red, cyan boxes) were particularly resistant to PGDM1400 and ePGDM1400v9, likely due to an increased number of V2 apex mutations among clade B viruses (Fig. S2D)(also observed by (Mkhize et al., 2023).

Given that the ebnAbs exhibited equal or superior potency to their parent bnAbs across all virus panels, we proceeded with passive transfer and challenge studies using the three ebnAbs: ePGT121v1-LS, ePGDM1400v9-LS, and VRC01.23-J1-LS.

### Selection of a combination of three SHIVs for a bnAb combination protection study

To evaluate the ability of a bnAb cocktail to protect against a diversity of viruses, we identified a mixture of SHIVs that can be neutralized by the combination of all three ebnAbs, but only partially neutralized by any single ebnAb. To this end, we selected three SHIVs – SF162p3 (clade B), T250-4 (clade AG) and CH505 (clade C) – that were each sensitive to two of the three ebnAbs described above (Fig. 2A). The cocktail of all three ebnAbs could neutralize 100% of the mixture containing these three SHIVs, but any single ebnAb could not (neutralization curves fig. 2A). Two of these challenge stocks were molecular clones (SHIV-T250-4 and SHIV-CH505) grown in PBMCs and one was a swarm that was expanded via serial passage in rhesus macaques (SHIV-SF162p3).

**Figure 2:**
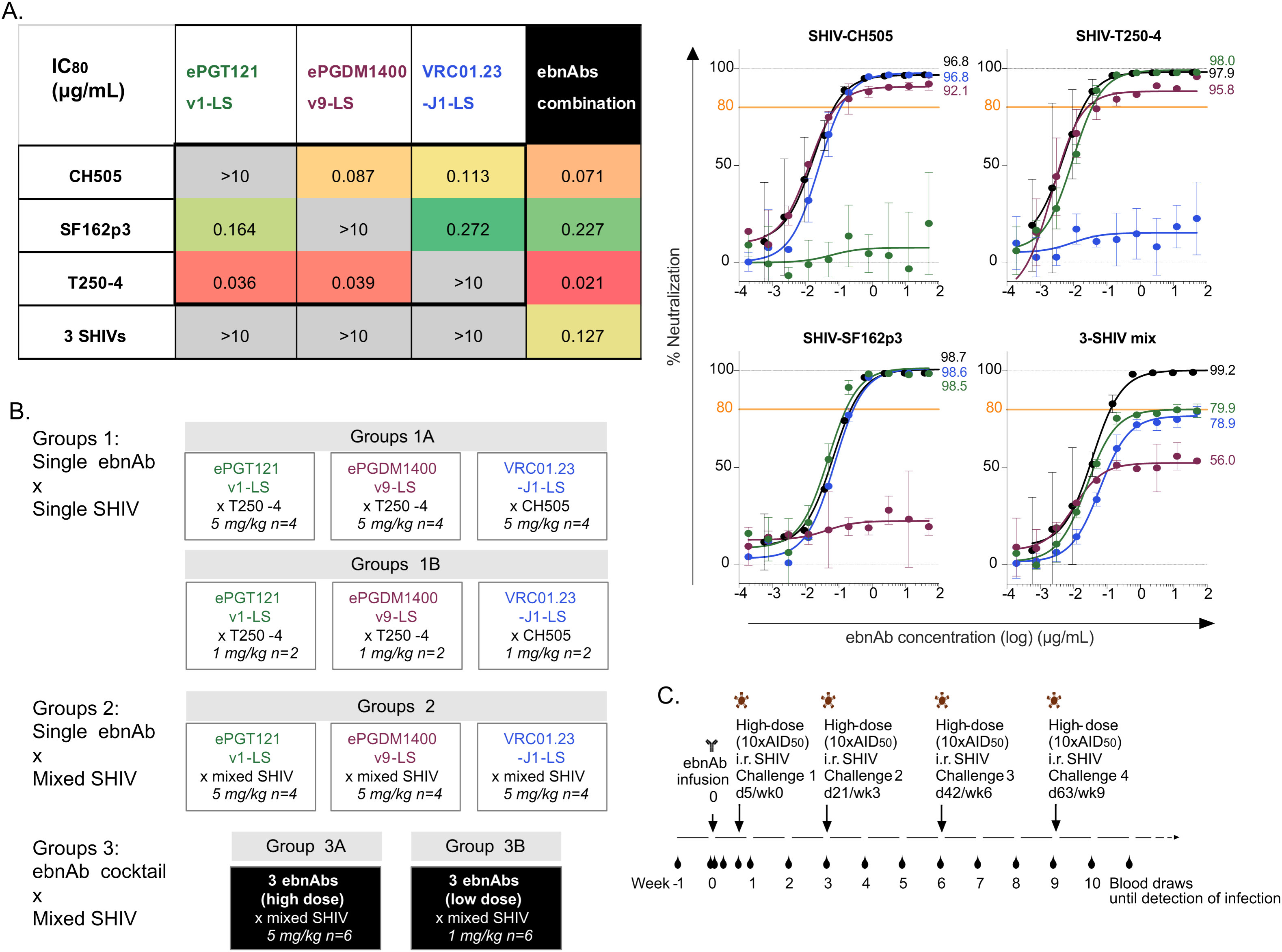
Design of a passive transfer and protection study with ebnAbs and a mixture of SHIV isolates. **A:** Neutralization IC_80_ (μg/mL) and curves of the 3 ebnAbs and their combination against each 3 selected SHIV and their mixture, as determined by *in vitro* TZMbl-infection-based assay. The concentration of the ebnAb combination refers to the sum of the individual ebnAbs concentrations. The numbers on the right of the curves show the maximum neutralization percentage reached by the curves. **B:** Animal group diagram of the study to evaluate the protection by each or the combination of the 3 ebnAbs. Antibody, SHIV, dose, and number of animals per group are specified in each box. **C:** Antibody(ies) administration, SHIV challenges and blood draws occurrences of the ebnAbs protection study.

This SHIV mixture was used in a high-dose repeat virus challenge study with single ebnAbs or a cocktail of all three. Rhesus macaques (RMs) were divided into to three main experimental groups: 1) single ebnAb infusion followed by multiple challenges with a single sensitive SHIV, 2) single ebnAb infusion followed by 3-SHIV mixed challenges, and 3) 3-ebnAbs cocktail infusion followed by 3-mixed SHIV challenges (Fig. 2B). Groups 1 and 3 had two different subgroups, each testing the ebnAbs individual concentrations at either 5 mg/kg or 1 mg/kg. For all groups and subgroups, we administered SHIV challenge at 5 days post-infusion (when antibody titers are reported to peak at mucosal tissues (Hessell et al., 2009)(Carias et al., 2021)(Lemos et al., 2024) and repeated every 3 weeks with weekly blood draws to monitor infection and ebnAb pharmacokinetics (PK) (Fig. 2C).

### ebnAbs are safe, well-tolerated, and exhibited half-lives expected for IgG1-LS mAbs in RM

Safety and tolerability of the three ebnAbs in RMs were assessed with a complete blood count (CBC) at several pre- and post-infusion timepoints (Fig. S3A). All parameters remained within or close to the normal range for healthy macaques at all timepoints, regardless of the ebnAb(s) dose. The ebnAbs longitudinal concentrations were measured via ELISA using anti-idiotype mouse IgA2 specific for each ebnAb Fab (Fig. 3 and S3B). Rapid clearance, likely driven by Anti-Drug Antibody (ADA) responses, were observed at 3-4 weeks post bnAb infusion for 10%, 20%, 40% and 16.6% of the macaques infused with ePGT121v1-LS, ePGDM1400v9-LS, VRC01.23-J1-LS and the ebnAb cocktail, respectively. We experimentally confirmed IgG-mediated ADA for 10% of RMs infused with ePGT121v1-LS, 20% of RMs infused with ePGDM1400v9-LS and 20% of those infused with VRC01.23-J1-LS (Fig. S3C). Half-lives were calculated to be 9.3 days for ePGT121v1-LS, 9.1 days for ePGDM1400v9-LS, and 15.0 days for VRC01.23-J1-LS (Fig. S3D), which is in the expected range for LS-containing human IgG1 mAbs in RM (Ko et al., 2014)(Rudicell et al., 2014)(Gautam et al., 2016)(Gautam et al., 2018). We note that insufficient data were collected for extended timepoints for some animals to enable accurate half-life calculation, so data for these animals were excluded from half-life calculations. Overall, there were no significant differences in the measured half-life of each bnAb between different doses (1 mg/kg of 5 mg/kg) or different regimens (single ebnAb or cocktail) (Fig. S3D).

**Figure 3:**
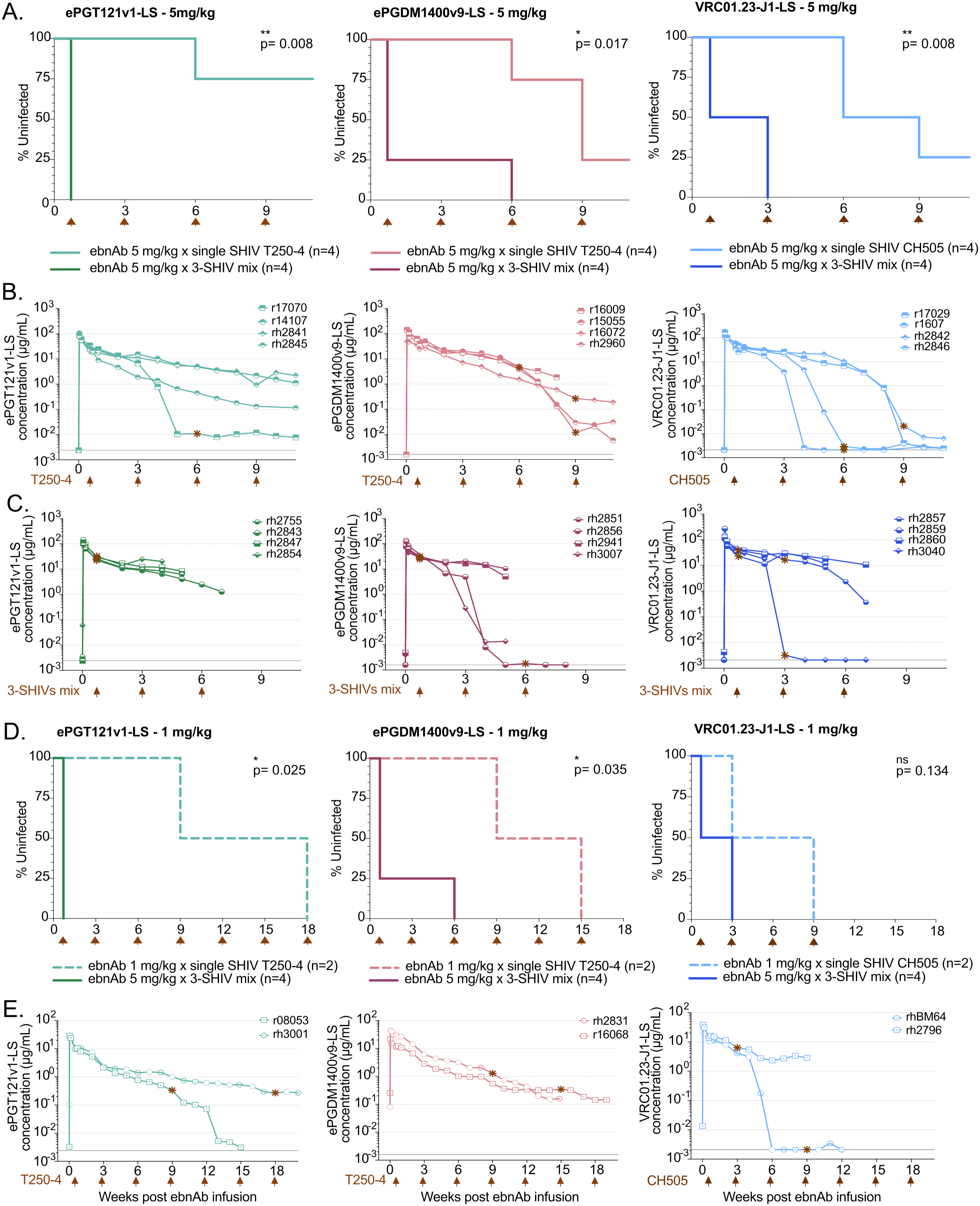
Evaluation of the protection conferred by each individual ebnAb against single SHIV and mixed SHIVs challenges. **A:** Kaplan-Meier analyses to assess infection rates in group 1A, 1B, and 2 animals that received ePGT121v1-LS (greens), ePGDM1400v9-LS (pinks) and VRC01.23-J1-LS (blues) at 5 mg/kg. Groups 1 animals were challenged with a single neutralization-sensitive SHIV (light shades) whereas group 2 animals were challenged with the 3-mixed SHIV (dark shades). Brown arrows correspond to the rectal SHIV challenges. All animals received 4 challenges. Statistical significances were calculated with the Log-rank (Mantel-Cox) test using GraphPad Prism. **B-C**: Longitudinal concentrations of ePGT121v1-LS (greens), ePGDM1400v9-LS (pinks) and VRC01.23-J1-LS (blues) for individual ebnAb at 5 mg/kg and single SHIV challenges (B) or 3-SHIV mix (C) receivers. Infection occurrences are represented by brown asterisks. Animal plasma that showed ADA in ELISA (Fig. S3C) are indicated with an “ADA” italic note. **D:** Same as (A), except the group 1B animals that received the single SHIV challenges were infused with individual ebnAbs at 1 mg/kg. **E**: Same as (B-C), for the group 1B animals that received individual ebnAb at 1 mg/kg and were challenged until to infection.

### Singly administered ebnAbs confer protection against a neutralization-sensitive SHIV, but not against a mixture containing one neutralization-resistant SHIV

As described above in the study design (Fig. 2B), the protective ability of ePGT121v1-LS, ePGDM1400v9-LS, and VRC01.23-J1-LS alone against repeated high-dose mucosal challenges of neutralization-sensitive SHIVs were assessed using three groups of four RMs, with each group receiving 5 mg/kg of either one of the three ebnAbs. All animals were challenged every three weeks with a single SHIV known to be sensitive to the administered ebnAb (either SHIV-T250-4 or SHIV-CH505 (groups 1A, Fig. 2B). Blood was collected each week and tested for infection using RT-qPCR. Infection was defined by a viral load above 200 copies vRNA/mL in plasma, and infectious challenge was inferred as the last challenge preceding the detection of infection. All animals were protected from at least 2 high-dose challenges, and none of the groups exhibited complete (100%) infection after four challenges (Fig. 3A and 3B, lighter shades). Three of four (75%) RMs that received ePGDM1400v9-LS (challenged with SHIV T-250-4) or VRC01.23-J1-LS (challenged with SHIV CH505) were infected after four challenges. Among RMs infused with ePGT121v1-LS, only one of four (25%) of animals was infected after four high-dose challenges (Fig. 3A).

Given the high protective efficacy of the ebnAbs against single SHIV challenge, we were not able to reliably calculate the serum breakthrough concentrations (defined as the highest ebnAb concentration at the inferred time of infection). To bolster these calculations, the experiment was repeated with two additional animals per ebnAb/SHIV pair, but at a lower dose of ebnAbs (1 mg/kg) and high-dose challenges were repeated until both animals became infected (group 1B, Fig. 2B). At 1 mg/kg, 100% infection was achieved for RMs that received ePGT121v1-LS, ePGDM1400v9-LS and VRC01.23-J1-LS after 7, 6 and 4 challenges respectively (Fig. 3D). The RMs that received 1 mg/kg VRC01.23-J1-LS and challenged with SHIV-CH505 showed breakthrough infection with fewer challenges, including one animal infected at challenge 2. These additional data allowed us to identify the highest serum concentrations for each ebnAb/SHIV pair that led to breakthrough infections, which were 0.33 µg/mL for ePGT121v1-LS/SHIV-T250-4, 4.56 μg/mL for ePGDM1400v9-LS/SHIV-T250-4, and 6.30 μg/mL for VRC01.23-J1-LS/SHIV-CH505 (Fig. 3B and E and Table 1). These serum titers are 9-, 117-, and 56-fold above the *in vitro* neutralization IC_80_, respectively.

**Table 1:**
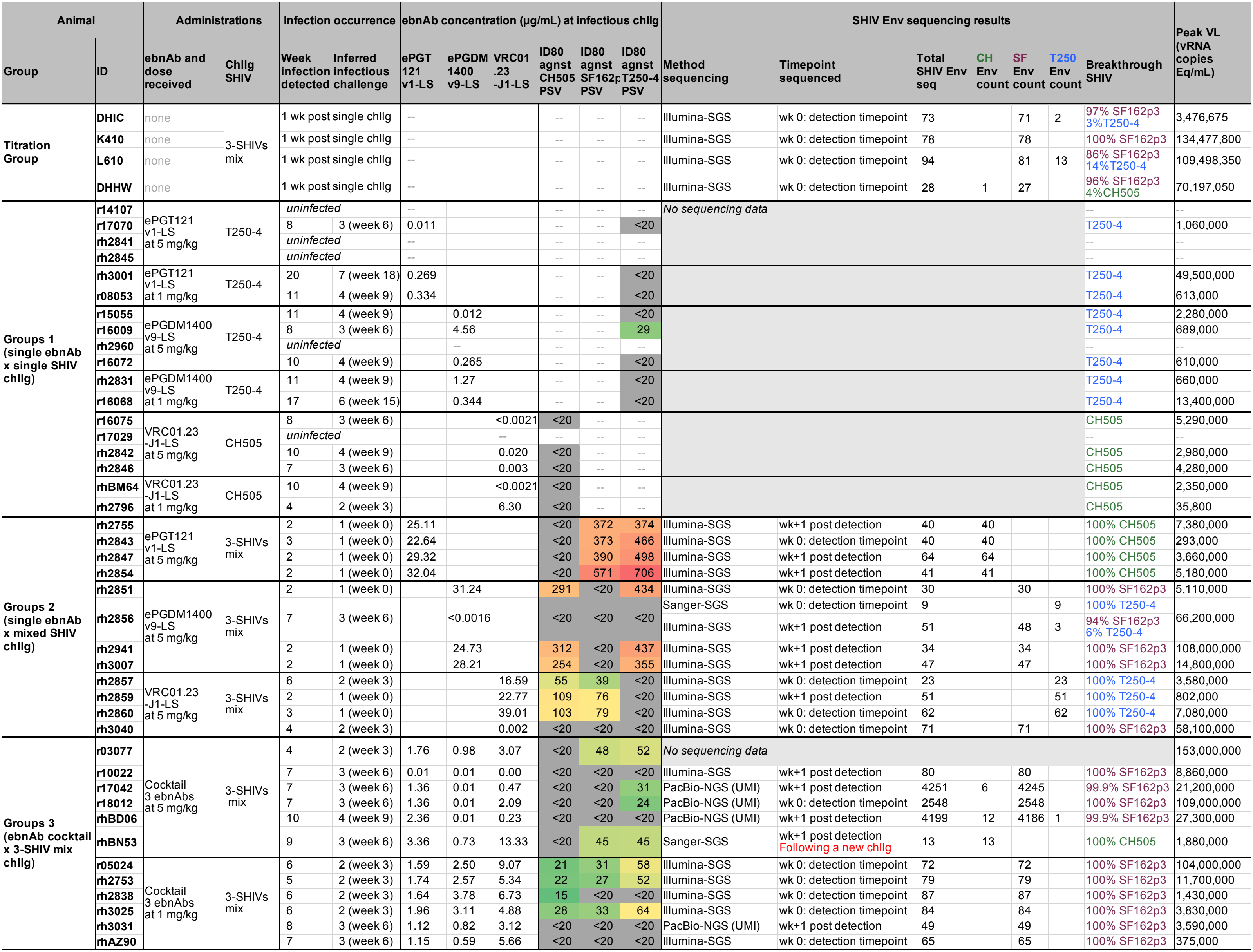
Administrations and infection details for all animals of the study. Chllg = challenge; wk = week; agnst = against. Of note, BN53, the only group 3 RM that seemingly brokethrough with CH505, had received an additional challenge the week prior the timepoint that could be sequenced, potentially skewing the SHIV Env breakthrough attribution.

As a comparative control, three groups of RM (n=4/group) were infused with one of the three ebnAb at 5 mg/kg and subsequently challenged with a mixture of all three SHIVs (groups 2, Fig. 2B). In 9/12 (75%) cases, RMs that received a single ebnAb but challenged with all three SHIVs were infected at the first challenge, with the exception of one RM infused with ePGDM1400v9-LS that became infected at challenge 3 and two RMs infused with VRC01.23-J1-LS that became infected at challenge 2 (Fig. 3A and C, darker shades). As expected, RMs that were challenged with a mixture of 3 SHIVs were significantly less protected in comparison to RMs that were challenged with a single SHIV (p=0.008, p=0.017 and p=0.008 for ePGT121v1-LS, ePGDM1400v9-LS and VRC01.23-J1-LS respectively)(Fig. 3A).

To identify the SHIV strain(s) that likely seeded infection among the RMs challenged with the mixed-SHIV, plasma with detectable VL were sequenced by Single-Genome Sequencing (SGS) (Table 1). In almost all cases, the infection was seeded by the SHIV resistant to the infused ebnAb. The exception was in cases when the infused ebnAb concentrations had fallen below protective titers, likely due to ADA-induced clearance, as observed for rh2856 (received ePGDM1400v9-LS) and rh3040 (received VRC01.23-J1-LS) (Table 1). RM infection correlated with undetectable plasma neutralizing activity at the inferred challenge timepoint that led to breakthrough infection (Table 1).

### A triple cocktail of ebnAbs affords protection against mixed SHIV challenge

We next evaluated the concentration required for a cocktail of all three ebnAbs to protect against the three SHIV mix. Two groups of 6 RM received a cocktail of ebnAbs each at 5 mg/kg or 1 mg/kg (for 15 mg/kg or 3 mg/kg of total mAb, respectively) (groups 3A and 3B, Fig. 2B). These animals were repeatedly challenged with the three SHIV mixture. Compared to the RMs that received a single ebnAb at 5 mg/kg (group 1B), 100% infection was significantly delayed for animals that received the three-ebnAb cocktail at 5 mg/kg (p=0.003, p=0.044 and p=0.007 for ePGT121v1-LS, ePGDM1400v9-LS and VRC01.23-J1-LS receivers, respectively)(Fig. 4A). Indeed, the RMs that received the higher antibody cocktail dose exhibited 100% protection after the first challenge, followed by 67% protection (4/6) after the second challenge, and 0% protection after 4 challenges. The RMs that received the lower antibody cocktail dose were all protected after the first challenge, 17% protection (1/6) after two challenges, and 0% protection after three challenges.

**Figure 4:**
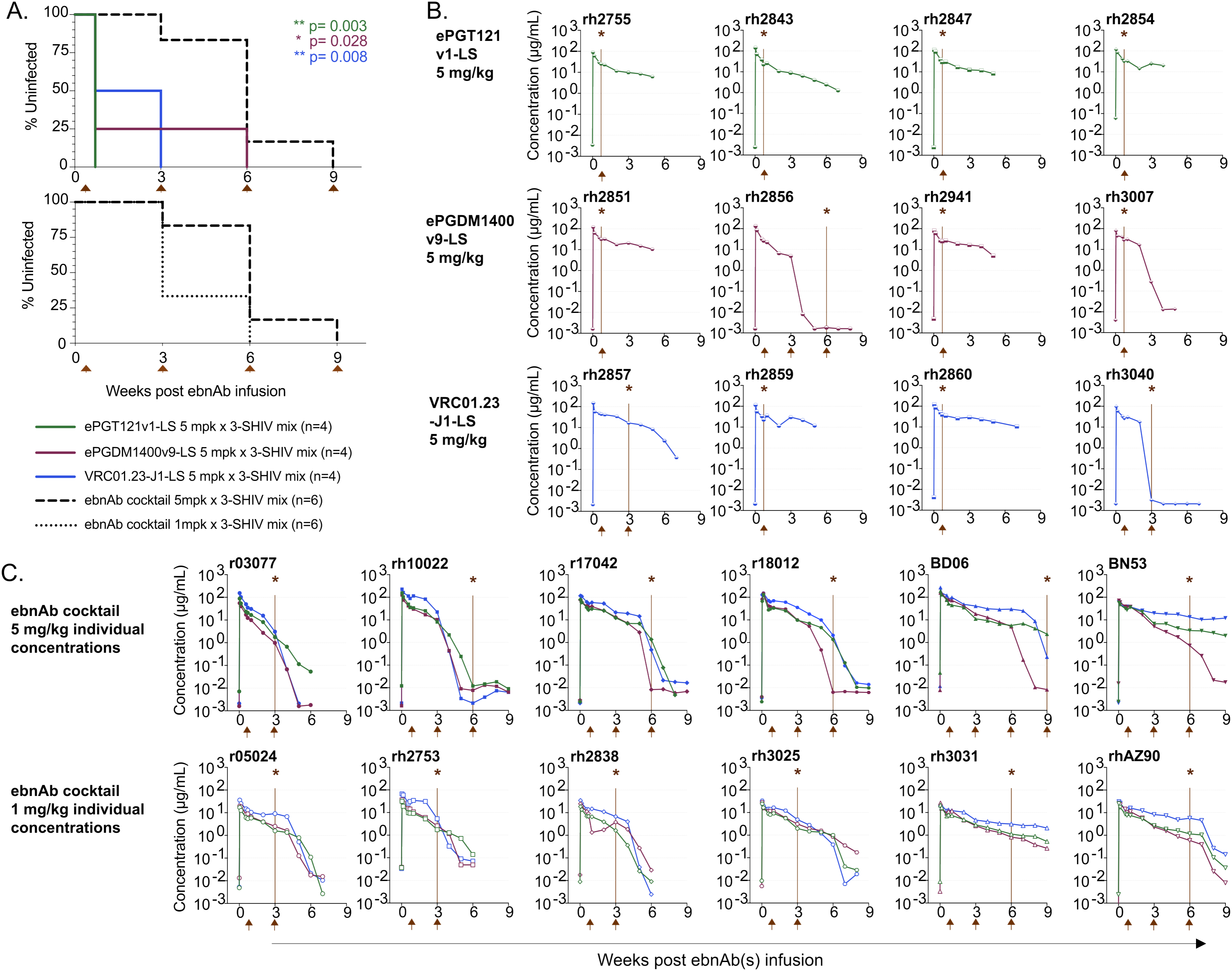
Evaluation of the protection conferred by ebnAb cocktails against 3-SHIV mix challenges. **A:** Kaplan-Meier analyses to assess infection rates in groups 2 (individual ebnAbs at 5 mg/kg), 3A (high dose cocktail receivers) and 3B (low dose cocktail receivers) against repeated 3-SHIV mix challenges. Statistical significances were calculated using with the Log-rank (Mantel-Cox) test using GraphPad Prism. **B-C**: ebnAbs longitudinal concentration and SHIV infection occurrences for animals from (B) group 2 (individual ebnAbs at 5 mg/kg), (C) 3A (high dose cocktail receivers) and 3B (low dose cocktail receivers). Green curves show ePGT121v1-LS concentrations, pink ePGDM1400v9-LS’s and blue VRC01.23-J1-LS’s. Vertical brown lines and asterisks indicate challenge of infection (cf Table 1).

Among RMs given the three ebnAb cocktail, breakthrough infection by the three SHIV combination challenge did not occur before serum concentrations were below 3.4 µg/mL, 3.8 µg/mL, and 13.3 μg/mL for ePGT121v1-LS, ePGDM1400v9-LS and VRC01.23-J1-LS respectively (Fig. 4C and Table 1). The sum of those concentrations is 20.5 μg/mL, i.e. 161-fold above *in vitro* IC_80_ of this ebnAb combination against the 3-SHIV mixture (Fig. 2A). For comparison, in the single ebnAb and single sensitive SHIV groups, the serum titers of ePGT121v1-LS, ePGDM1400v9-LS and VRC01.23-J1-LS were 9-, 117-, and 56-fold above the *in vitro* neutralization IC_80_, respectively. In contrast, RMs that received single ebnAbs and challenged with the mixed SHIV all became infected despite high ebnAb concentrations (>33 μg/mL) (Fig. 4B and Table 1).

### PT_80_≥ 200 is confirmed as a biomarker of prevention in this 3-ebnAb combination against 3-SHIV mix repeated challenges model

We next examined how the predicted serum ID_80_ titer (PT_80_) of the 3-ebnAb combination correlated with their prevention against the mixed SHIV challenge. For all animals except group 1B (the non-protected), the PT_80_ was calculated with an additive model (Kong et al., 2015) (Fig. S5A) using the experimentally assessed IC_80_ (Fig. 2A) and the longitudinal ebnAbs concentrations extrapolations (Fig. 3). Preventive Efficacy (PE) was reported for each challenge as the percentage of animals remaining uninfected at respective PT_80_ (Fig. 5). Overall, no infection was observed when PT_80_>200 regardless of whether the animals had received individual ebnAb against single SHIV challenges (groups 1) or 3-ebnAb combinations against 3-SHIV mix challenges (groups 3).

**Figure 5:**
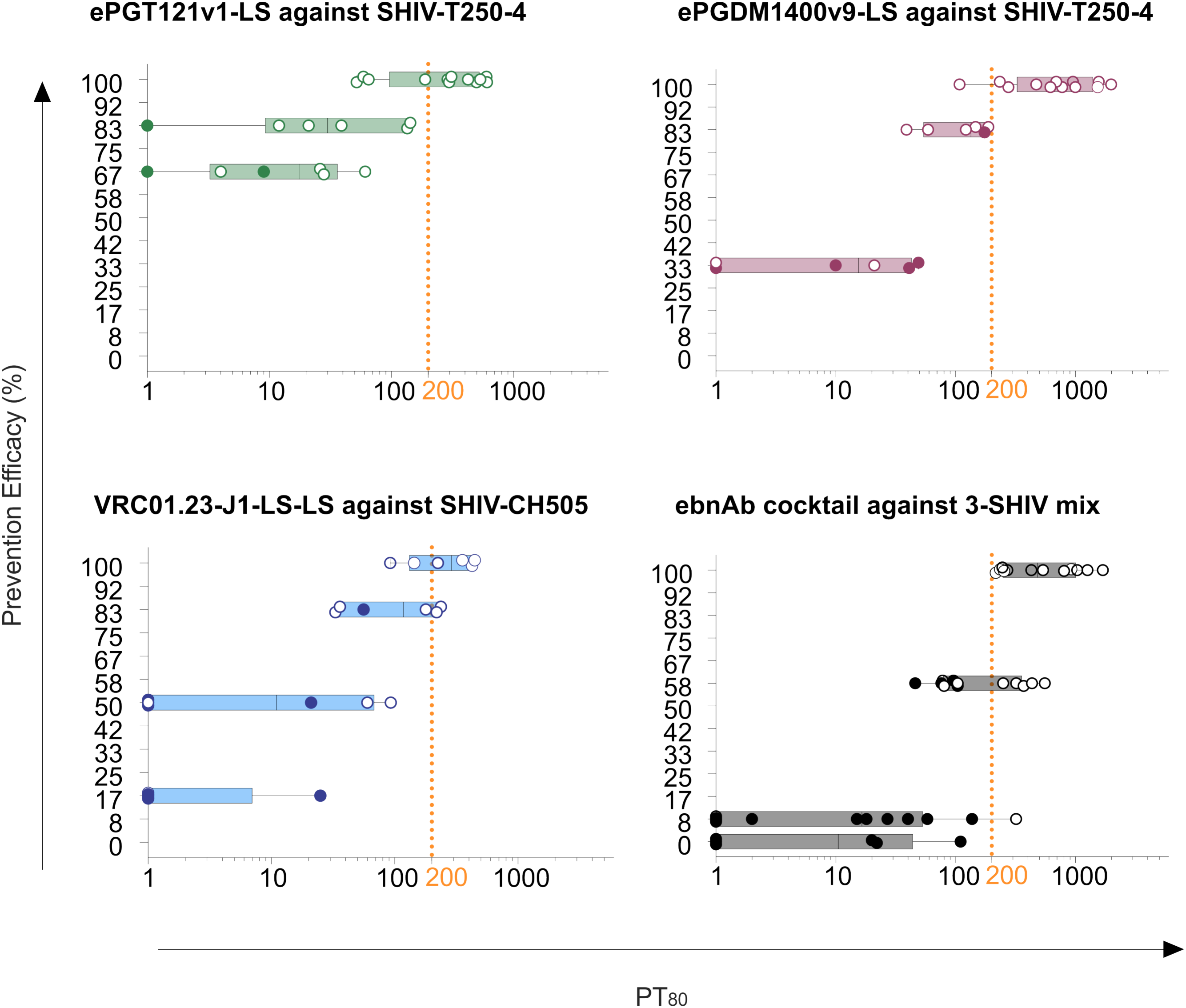
Protective Efficacy (PE) in function of the PT_80_ for all challenge time point. PT_80_ were calculated as the ratio of the ebnAb(s) serum concentration on the *in vitro* IC_80_, as evaluated Fig. 2A (see calculation details Fig. S5). The PT_80_ of each animal plasma of groups 1 and 3 animals at each challenge timepoint were positioned on the plot based on the Prevention Efficacy (PE)(%), i.e. the survival percentage of the whole subgroup at that specific timepoint. For groups 1 (single ebnAb and single SHIV receivers), only the 4 first challenges were considered, since the group 1A animals were not challenges further. For each PE threshold, PT_80_ are distributed in a box with median and 25 and 75^th^ percentiles and whiskers for min and max values. Empty dots correspond to non-infected animals while full dots correspond to infected animals. The vertical orange dotted line corresponds to PT_80_ = 200.

Having determined that protection appears to correlate well with PT_80_ > 200 in this system, we sought to determine the best PT_80_ calculation for a bnAb combination against a viral mixture. To this aim, we compared different PT_80_ calculation options with experimental plasma ID_80_ evaluated by micro-neutralization assay, for a subset of plasmas from the different animal groups. Using the additive model (Kong et al., 2015) the IC_80_ of 3 bnAbs against 1 given virus is the reciprocal of the sum of the reciprocal of each bnAb IC_80_ against that virus (i.e. IC_80_ = 1/(1/IC_80__1 + 1/IC_80__2 + 1/IC_80__3)) (Fig. S5A). Given that this study evaluated mixed-SHIV challenges, we performed the calculations using the geomean or the maximum of the 3-bnAbs combination IC_80_ against each individual virus (Fig. S5B). For the single ebnAb against single SHIV control group, experimental ID_80_ and calculated PT_80_ were similar, although most of them were non-neutralizers (challenges that seeded infection) (Fig. S5C). For the ebnAb cocktail against the 3-SHIV mix, the PT_80_ calculated based on the maximum IC_80_ was closer to the ID_80_ obtained experimentally than the PT_80_ calculated based on the geomean IC_80_ (Fig. S5D).

### Differences in virus replicative capacity may skew the distribution of founder viruses

We next investigated the virus breakthrough dynamics from these challenge studies. First, we sequenced the virus challenge stocks by SGS (Fig. 6A and S6A) and confirmed that each inoculum comprised a diverse swarm with 69%, 75% and 40% unique sequences for SHIV-CH505, SF162p3 and T250-4, respectively.

**Figure 6:**
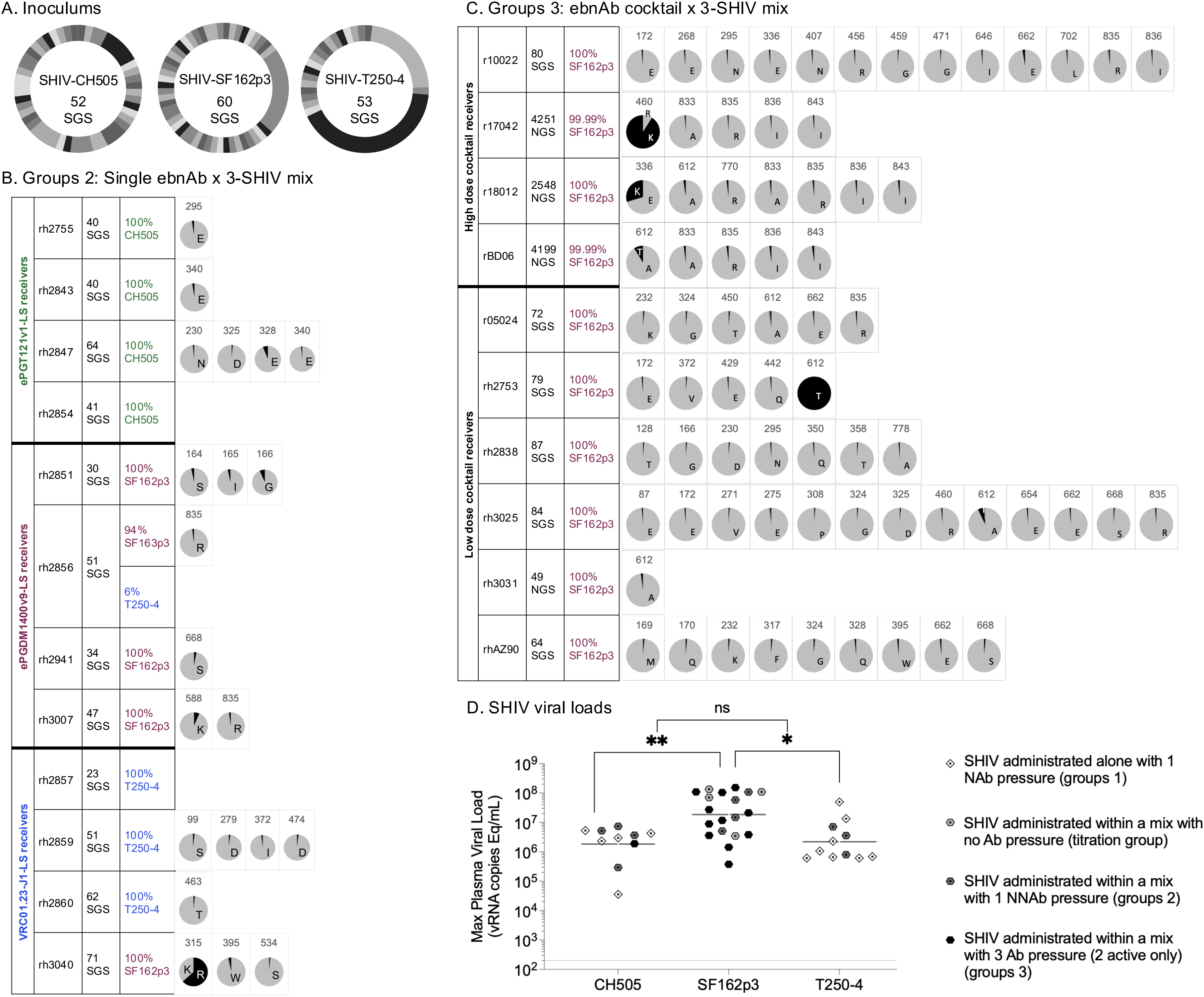
SHIV Env diversity pre and post infection. **A.** SHIV Env diversity of the 3 SHIVs inoculum swarm. Each shade represents a unique sequence. **B.** Seeding SHIV distribution and Env variations in the groups 2 animals (single ebnAb and 3-SHIV mix recipients). Wk 0 and wk+1 refer to the timepoint post detection of the infection that could be sequenced. The pie charts show the amino-acid variations that are in the administered ebnAb signature and have a frequency above 1%. The signatures were originated from the parental bnAb signatures (LANL Env features compilation)(Bricault et al., 2019). **C.** Seeding SHIV distribution and Env variations in the groups 3 (ebnAb cocktails and 3-SHIV mix recipients). Wk 0 and wk+1 refer to the timepoint post detection of the infection that could be sequenced. The pie charts show the amino-acid variations that are in the administered ebnAbs signatures and have a frequency above 1%. **D.** Peak Viral Loads of the three SHIVs *in vivo*. Keys indicate the Ab pressure context.

Unfortunately, we were not able to recover any sequences from the single antibody followed by single SHIV challenge group. Analysis of the single antibody followed by mixed SHIV group revealed that the dominant founder virus was seeded by the most neutralization-resistant SHIV to that antibody. Moreover, as reported previously, despite the swarm of the inoculum, most infections were seeded by a single founder isolate with evidence of some sub-variants. One notable exception was for animal rh2856 that received ePGDM1400v9-LS, which showed two founder viruses (SF162p3 and T250-4)(Fig. 6B and Table 1). Another exception was for animal rh3040 that received VRC01.23-J1-LS and for which infection was seeded by SF162p3 instead of T250-4. In both cases, infections occurred at the second challenge or later, which led to sub-neutralizing concentrations of the ebnAbs at the time of challenge (Fig. S3C).

Evaluation of breakthrough sequences by SGS and/or NGS for the 3-antibody cocktail group challenged with a mixture of 3 SHIVs found, in most cases (at least 10/12), that breakthrough infection was driven by SHIV-SF162p3 (Table 1, Fig. 6 and Fig. S6C). These infections only occurred when the concentrations of ePGT121v1-LS and VRC01.23-J1-LS fell below the 200 PT_80_ threshold (Fig. 5 and Table 1). In some cases, more sensitive NGS sequencing revealed evidence of multiple founder viruses, as shown for animals r17042 and rBD06. Notably, the frequency of these variants was extremely low and NGS library preparation artifacts could not be ruled out. In the case of animal BD06, we also identified a recombinant sequence where a 48 amino acid fragment from CH505 was inserted into SF162p3 between positions 133 and 185. This was the only recombination event observed in this study.

We next evaluated some of the higher frequency SF162p3 mutations (notably K315R, E336K, R460K, and A612T)(Fig. 6B and C) in neutralization assays and report that none of the variants tested showed increased resistance to the ebnAb(s) that was delivered (Fig. S7). These data suggest that the breakthrough founder viruses emerged as a result of sub-neutralizing bnAb concentrations rather than the selection of neutralization-resistant Env variants.

Notably, SF162p3 was the dominant founder virus across all animals in the ebnAb cocktail and mixed SHIV group. This observation is consistent with SF162p3 being the least potently neutralized SHIV by the ebnAb cocktail (Fig. 2A). This isolate was also passaged *in vivo* through animals whereas the other two strains were expanded *in vitro*, suggesting a higher fitness advantage. Indeed, we did observe a more diverse inoculum swarm for SF162p3 compared to the other isolates (Fig. 6A) and significantly higher peak viral loads following breakthrough infection (Fig. 6D and S4 and Table 1).

## DISCUSSION

HIV is one of the most antigenically diverse viruses in global circulation, and sterilizing immunity is widely considered to be essential to prevent the establishment of persistent, lifelong infection. The development of an efficacious vaccine will need to elicit relatively high and sustained antibody titers to protect against the majority of global isolates. Similarly, the advancement of HIV bnAbs for prophylaxis, treatment, or functional cure will similarly require a combination that can adequately counter this magnitude of diversity. We evaluate in this study a combination of three HIV bnAbs — ePGT121v1-LS, ePGDM1400v9-LS and VRC01.23-J1-LS — that have been engineered for exceptional potency. This combination shows unprecedented theoretical coverage of greater than 90% against historical and contemporary strains at a very stringent IC_80_ cut off of 0.3 μg/ml. The broad and potent neutralization activities of these antibodies indicate that they might be optimistic candidates to assess the robustness of protection against diverse HIV virus challenge, which can inform how to optimize HIV vaccine design strategies and the selection of HIV bnAb combinations for passive transfer prophylaxis and treatment. Accordingly, we performed passive transfer of this potent antibody cocktail against a repeat high-dose, mixed SHIV challenge to better reflect the difficulty of protecting against diverse HIV isolates in the field.

As expected, the delivery of single bnAbs resulted in protection against single neutralization-sensitive SHIVs, but no protection against a mixture of 3 SHIVs containing a resistant strain. This protection was achieved if the PT_80_ titers at the time of challenge were above 200. Interestingly, for all three antibodies, > 80% protection was still maintained when the PT_80_ titers fell below 200 with ePGT121v1-LS as the most extreme example of ∼83% protective efficacy at a PT_80_ of 30. For animals that received a single HIV bnAb and mixed SHIV challenge, the breakthrough virus in most cases was identified as the neutralization-resistant isolate. However, there were two exceptions where a neutralization-sensitive isolate established infection and in both cases, the antibody titers had dropped to subneutralizing levels at the time of infection.

Similarly to passive transfer of individual mAbs, when prophylaxis was evaluated as an antibody cocktail against a mixed SHIV challenge, we observed full protection if the PT_80_ titers at the time of challenge were above 200. Notably, when PT_80_ titers dipped below 200, protection was less robust compared to the individual antibodies. These data might indicate that there may be more opportunities to seed infection when the challenge virus is a mixed swarm, likely because any dip in antibody titers for any one of the three mAbs would reduce the overall neutralization titer of the cocktail against the challenge virus. More specifically in this case, if either VRC01.23-J1-LS and ePGT121v1-LS dropped below protective titers, SHIV-SF162p3 rapidly established infection. Consistent with previous SHIV or SIV studies, virus sequencing confirmed a replication bottleneck that led to founder viruses with lower sequence diversity compared to the challenge inoculum. These variants remained neutralization sensitive to the delivered antibody, indicating that breakthrough infections were driven primarily by declining bnAb concentrations rather than the emergence of escape variants. A recent SIV study reported that bnAbs can mask subclinical infection even at concentrations well above protective thresholds (Gonelli et al., 2025). Because viral barcoding was not employed in the present study, subclinical infection cannot be formally excluded. However, detectable breakthrough occurred only after challenges in which protective bnAb concentrations had decayed below the PT_80_ threshold of 200, and no viral blips were observed under conditions of maintained protection. Whether bnAb combinations provide true sterilizing immunity above this threshold, or suppress viremia while permitting low-level infection, was not fully addressed by this study. Notwithstanding, the consistency across experimental conditions substantially strengthens the case for PT_80_ as a reliable biomarker for combination bnAb protective efficacy regardless of the challenge virus.

In at least 10 of 12 animals, the founder virus from the mixed SHIV swarm was SF162p3, the most resistant SHIV of the mixture (Fig. 2A). SF162p3 also showed significantly higher peak viral loads post-infection in comparison to SHIV-CH505 and SHIV-T250 (Fig. 6D and S4). These data indicate a potential difference in viral fitness and/or replicative capacity among the three challenge strains, which skews the distribution of founder viruses despite challenging with a mixed stock that contained a relatively equal AID50 titers. Indeed, there is limited data on whether differences in virus fitness or replicative capacity might generally affect the protective efficacy of neutralizing antibodies.

Taken together, these results support a tractable framework for predicting bnAb combination efficacy: *in vitro* neutralization potency of each antibody against a representative virus panel, combined with pharmacokinetic data for each combination component, is sufficient to approximate protective capacity *in vivo*. This work thus provides an important proof-of-concept foundation for the clinical evaluation of bnAb combinations in humans. For vaccine design, these data also support the need to elicit sustained HIV bnAbs titers across multiple specificities to greatly increase the likelihood of protective efficacy against global isolates.

## MATERIALS AND METHODS

### BnAb engineering

ePGT121v1 and ePGDM1400v9 were modified from their parental version PGT121 and PGDM1400 via yeast-display and directed evolution. VRC01.23 was engineered from the CD4bs targeting bnAb VRC01 (Wu et al., 2010) by structure guidance (Liu et al., 2019)(Kwon et al., 2021). Briefly, the HC contains the mutation G54W to mimic the CD4 receptor hydrophobic pocket, the LC has N-terminal deletion to better accommodate the variable Env V5 lengths and conformations, the CDRH3 was swapped with VRC07’s (Rudicell et al., 2014) to increase surface binding to gp120 and the HC FR3 loop was swapped with VRC03’s (Wu et al., 2010) for extended interaction with gp120 too. VRC01.23-J1 is a further enhanced version for improved manufacturability and half-life, with minimal effect on neutralization.

### ebnAbs production

All 3 ebnAbs were produced recombinantly as human IgG1, with the LS substitution in the Fc aiming at enhancing their half-lives (Zalevsky et al., 2010a). Heavy and light chains plasmids were co-transfected in the Expi293 Expression System (Gibco™ # A14635) using a 1:2.5 ratio with the transfection reagent FectoPRO (Polyplus #101000014), following manufacturer’s instructions. 300mM valproic acid (Sigma-Aldrich #P4543-100G) and 45% glucose (Sigma-Aldrich #G8769-100ML) were added 24hrs post-transfection. Cell supernatants were harvested and sterilized through 0.22 um filtration 5 days post-transfection. Immunoglobulins were then purified in an endotoxin-free manner by affinity using Protein A Sepharose (Cytiva #17-1279-03) and acidic elution (Thermo Fisher Scientific #PI21009). The endotoxin-free protocol includes thorough NaOH washing of all materials required for purification and checking for endotoxin content for all buffers used. Endotoxin levels were then checked with the Endosafe® Nexgen-PTS^TM^ (Charles River) using Endosafe LAL cartridges 10-0.1 (Charles River #PTS201F). The levels were under 0.5 EU/mg before administration to animals.

### Simian Human Immunodeficiency Viruses (SHIV)

SHIV are Simian Immunodeficiency Virus from macaques (SIVmac) modified with structural and regulatory elements expressing HIV Env (Hatziioannou & Evans, 2012). In this study, we have used SHIV-CH505-375H (clade C) and SHIV-T250-4-375HWY (clade AG) optimized and produced by the George Shaw Laboratory (Li et al., 2016)(Li et al., 2021) and SHIV-SF162p3 (clade B) from the Oregon Health & Science University (OHSU) (Harouse et al., 1999)(Harouse et al., 2001) (NIH AIDS Reagent Program catalog no. 6526). SHIV-CH505 and SHIV-T250-4 were generated in HEK293T cells and propagated in primary rhesus and human CD4+ T cells. SHIV-SF162p3 was isolated from lymph node mononuclear cells (LNMC) of rhesus macaque infected with SHIV-SF162P3 via serial blood-bone marrow transfusions (NIH AIDS Reagent Program catalog no. 6526) and propagated in stimulated rhesus macaque PBMC and then in magnetically enriched CD4+ macaque splenocytes at OHSU. SHIV-CH505, T250-4 and SF162p3 stock dilution corresponding to 1 AID50 (the dose responsible for 50% animal infection) were estimated through titration studies and were 1:80, 1:160 and 1:100 respectively.

### Rhesus macaques

The 42 rhesus macaques (*Macaca mulatta*) used in this study were housed at the Wisconsin National Primate Research Center (WNPRC) in a BSL2+ facility. They were aged from 4 to 20 years (mean 7.8 +/- 4.4 years) and randomly divided (Fig. S1D). The animals were handled in accordance with the standards of the Association for the Assessment and Accreditation of Laboratory animal (AAALAC) and the University of Wisconsin Research Animal Resources Center and Compliance unit (UWRARC) and in compliance with the principles described in the *Guide for the Care and Use of Laboratory animals*. The University of Wisconsin-Madison Institutional Animal Care and Use committee approved the animal experiments (protocol number G006230). Animals were monitored twice a day by animal care and veterinary staff. Some animals were reported in previous study. The WNPRC Colony Records Unit keeps complete colony records of all manipulations and drug treatments, as well as major and minor surgeries, performed on the monkeys through their lifetimes. This data is reviewed by the principal investigator, project director, and WNPRC veterinary staff before assigning monkeys to this protocol. This facilitates multiple usage of all monkeys when possible and ensures that previous use will not compromise an animal’s health and the proposed research.

The ebnAbs ePGT121v1-LS, ePGDM1400v9-LS and VRC01.23-J1-LS were administrated intravenously to each animal at either 1 mg/kg or 5 mg/kg, individually or in combination, five days prior the first challenge. The SHIV challenges were performed intra-rectally, using doses of 10AID50 for each SHIV at day 5, 21, 28 and every 3 weeks post-ebnAb(s) infusion, until detection of infection. Blood draws were performed at d-6, pre-ebnAb(s) infusion, 6 hours post-ebnab(s) infusion, d1, d4, d5, d7 and then every week until infection detection, to monitor viral load (VL), ebnAb pharmacokinetics (PK) and perform Viral Sequencing on appropriate time points. The data were not collected in a blind manner. No animal has been excluded from analysis.

### Plasma viral RNA quantification

Infections were detected based on plasma viral RNA quantification performed at the WNPRC. Viral RNA was isolated from plasma samples using the Maxwell Viral Total Nucleic Acid Purification kit on the Maxwell 48 RSC instrument (Promega). Viral RNA was then quantified using a highly sensitive RT-qPCR assay based on the one developed by (Cline et al., 2005). RNA was reverse transcribed and amplified using the TaqMan Fast Virus 1-Step Master Mix qRT-PCR kit (Applied Biosystems™ #4444434) on the LightCycler 480 instrument (Roche) and quantified by interpolation onto a standard curve made up of serial tenfold dilutions of in vitro transcribed RNA. RNA for this standard curve was transcribed from the p239gag_Lifson plasmid kindly provided by Dr. Jeffrey Lifson, NCI/Leidos. The final reaction mixtures contained 150 ng random primers (Promega), 600 nM each primer and 100 nM probe. Primer and probe sequences are as follows: forward primer: 5’-GTCTGCGTCATPTGGTGCATTC-3’, reverse primer: 5′-CACTAGKTGTCTCTGCACTATPTGTTTTG-3′ and probe: 5′-6-carboxyfluorescein-CTTCPTCAGTKTGTTTCACTTTCTCTTCTGCG-BHQ1-3’. The reactions cycled with the following conditions: 50°C for 5 minutes, 95°C for 20 seconds followed by 50 cycles of 95°C for 15 seconds and 62°C for 1 min. The limit of detection of this assay is 200 copies/ml.

### Cell lines

HEK293T cells (ATCC CRL-3216) were used for HIV pseudotype viruses and replication-competent SHIV production. TZMbl cells (JC53BL-13, NIH AIDS Research & Reference Reagent Program) were used for neutralization assays (see below). Both cell lines are maintained in Dulbecco’s Modified Eagle Medium (DMEM) (Gibco™ #10313021) completed with 10% FBS (Omega Scientific #FB-02), 2 mM L-Glutamine (Gibco™ A2916801) and 100 U/mL Penicillin/Streptomycin (Gibco™ # 15140122) and passaged every 3-4 days using trypsine-EDTA (Gibco™ #25200056). FreeStyle HEK 293 cells (Gibco™ # R79007) were used for SHIV Env expression. They are passaged and maintained in suspension in FreeStyle 293 media (Gibco™ #12338018).

### HIV pseudotype viruses production

To produce HIV pseudotype viruses, adherent HEK293T cells (ATCC, CRL-3216) were resuspended and diluted in complete DMEM, seeded for 1.5*10^6 cells final in 100mm round tissue culture sterile dishes (Corning #430293) and incubated overnight at 37 °C. HIV envelope (Env) plasmids and an env-deficient backbone plasmid (psg3DEnv) were mixed at a 1:2 ratio in Opti-MEM (Thermo Fischer Scientific #31985088) and combined with transfection reagent PEI MAX 40 kDa (PolySciences #24765). After a 25-minutes incubation at room temperature, the mixture was added dropwise to the HEK293T cell culture. Supernatants containing the pseudotype viruses were collected 72 hours post-transfection, aliquoted and stored at -80C until further use for titration or neutralization assays.

### Neutralization assay

Neutralization assays on pseudotype viruses were performed on BSL2+ while those on replication-competent SHIV on BSL3 conditions. Serially diluted bnAbs were incubated with HIV pseudoviruses or SHIV in half-area 96-well white plates (Corning #3688) using DMEM complete. Following 1-hour incubation at 37 °C, TZM-bl cells with diluted DEAE-dextran in a final concentration of 5 μg/mL were added at 200,000 cells/well and incubated for 72 hours at 37 °C. Subsequently, culture media was aspirated, and cells were lysed using cell culture lysis reagent (Promega #E153A) followed by 20 minutes incubation at room temperature on a shaker. Then resuspended luciferase assay substrate (Promega #E151A) was added to the wells and the emitted light intensity was measured with a luminometer (Biotek Synergy H1).

### Measuring ebnAb concentrations by ELISA

ebnAb concentrations throughout time were evaluated by binding activity of ebnAb-infused sera compared to corresponding ebnAb standard to anti-idiotype specific for each ebnAb, that were provided by a CRO. Hence, the detections of ePGT121v1-LS, ePDGM1400v9-LS, and VRC01.23-J1-LS antibodies were performed by coating separate plates with the anti-idiotypes AbD44649, AbD44694, and AbD45230, respectively. 96-well flat-bottom assay plates (Corning Inc #3690) were coated with 25 μL/well of a 4 μg/mL solution of IgG anti-idiotype specific to the ebnAb of interest. After overnight incubation at 4°C, the plates were washed three times with 150 μL/well of a 0.05% Tween 20-1xPBS solution using an automated plate washer (Biotek 405 Select). All subsequent washing steps were performed as such. Coated plates were then blocked with a 3% BSA-PBS solution (50 μL/well) (Sigma-Aldrich #A9647) at room temperature (RT) for 1 hour. Solutions of ePGT121v1, ePDGM1400v9, and VRC01.23-J1 at 15 μg/mL were prepared as reference standards. Sera were used neat for all time points except those before 6hr post-infusion and day 14 that were pre-diluted. In 96-well round-bottom plates (Corning Inc #3788), both standards and serum samples underwent 1:3 serial dilution in 1% BSA-PBS. After washing the previously blocked plates, 25 μL from each of the serially diluted samples was transferred from the dilution plates to the assay plates. Plates were incubated at RT for 1 hour. Another round of washes was performed before the addition of 25 μL of alkaline phosphatase-conjugated IgG Fc anti-human (Jackson ImmunoResearch #109-055-098), diluted 1:1000 in PBS-BSA 1%. Plates were incubated at RT for 1 hour. To detect the reaction, phosphatase substrate tablets (Sigma-Aldrich #S0942) were solubilized in a buffer containing MgCl_2_ 0.02M, Na_2_CO_3_ 0.15M NaN_3_ and 0.015M, pH 9.8 for a final concentration of 1mg/mL. The substrate solution was dispensed at 25µL/well onto the plates. After incubating at RT for 16 minutes, the plates were read in a plate reader (Biotek Synergy H1) at 405 nanometers.

### Detection of Anti-Drug Antibody responses (ADA) with ELISA

To evaluate possible anti-drug antibody responses (ADA), ELISAs were performed on serum or plasma from the animals from day 0 (pre-infusion), day 4, day 7, day 14, day 21, and day 28 (with exception for rhBD06 where day 35 was used instead of day 28). Antibodies ePGT121.v1, ePGDM1400.v9, and VRC01.23-J1 underwent enzyme digestion using IdeZ protease (NEB #P0770S) and purification to separate the F(ab’)_2_ and the Fc. Half area 96 well flat bottom plates (Corning Inc #3690) were coated with 25µl at 4µg/ml of either F(ab’)_2_ of interest or Fc in PBS and incubated overnight at 4°C. Plates were then washed with 150µl 0.05% tween20-1xPBS 3 times with a plate washer (Biotek 405 Select) (all subsequent washes were performed as such). Plates were then blocked with 50µl 3% BSA (Sigma-Aldrich #A9647) and incubated for 1 hr at RT. After washing 3 more times, 25µl of a prepared 3-fold serial dilution of 1:20 diluted serum/plasma samples in 1xPBS-BSA 1% were added to the assay plates. Following a 1-hr incubation at RT, the plates were washed 3 times. Next, 25µl of alkaline phosphatase-conjugated goat IgG Fc anti-human (Jackson ImmunoResearch #109-055-098) (used for F(ab’)_2_ coated plates) or alkaline phosphatase-conjugated goat IgG F(ab’)_2_ anti-human (Thermo Scientific #31312) (used for Fc coated plates), diluted 1:1000, was added. The plates were then incubated again for 1hr at RT. Plates were washed 3 times. After adding 25µl of phosphatase substrate tablets (Sigma-Aldrich #S0942) solubilized in a buffer containing MgCl_2_ 0.02M, Na_2_CO_3_ 0.15M NaN_3_ and 0.015M, pH 9.8 for a final concentration of 1mg/mL, the reaction was measured at 405nm using a plate reader (Biotek Synergy H1). Blank wells with assay diluent were used as a positive control by using the opposite secondary Ab to confirm reaction. The endpoints titers were defined as the reciprocal of the greatest dilution with an OD value above five times the mean background signal (no sample).

### SHIV cDNA recovery for Env sequencing

Viral RNA (vRNA) extractions were performed on plasma samples using the QIAamp Viral RNA Mini Kit (QIAGEN #52906). For plasma samples with >250,000 RNA copies/ml, volumes to extract vRNA from were calculated targeting a final quantity of 120 – 140,000 RNA copies. For plasma samples with <250,000 RNA copies/ml, full 400-500µL vials underwent RNA concentration (90 minutes centrifugation at 23,600g and 4°C) prior going through the same RNA extraction protocol (defined by manufacturer). vRNAs were eventually eluted in 60µl RNase-free water (Invitrogen #AM9916). Reverse transcription (RT) was immediately conducted. Each RT-PCR reaction were performed on the full 60µL vRNA volume, to which were added the following final concentrations: 1x RT buffer, 0.5 mM dNTP (Invitrogen #R0193), 5 mM DTT, 2 units/μl RNaseOUT (Thermo Fisher Scientific #10777019), 10 units/μl SuperScript reverse transcriptase (Invitrogen Life Technologies #18080085 or #18090200), and 0.25 μM SHIV-specific primer SIVmac.R.R1 (5’-CACTAGCTTACTTCTAAAATGGCAG-3’)(Li et al., 2016). The reaction mixture was incubated at 50°C for 90 minutes. The reaction was then heat-inactivated at 85°C for 5 minutes and treated with 0.1 U/µL final RNaseH (Invitrogen #18021014) at 37°C for 20 minutes. The newly synthesized cDNA (∼1000 copies/µL) was either used immediately or stored frozen at -20°C.

The cDNA used for SGS had no UMI and were synthetized with the SuperScript III. Most cDNA synthetized for NGS had transcripts-specific UMIs and a sample-specific barcode (inserted through the RT-PCR primer SIVmac.R.R1), were synthetized with the SuperScript IV and were purified with RNAClean XP magnetic beads (Beckman Coulter #A63987).

### SHIV Env identification using Next Generation Sequencing (NGS)

NGS was performed on the PacBio platform, using a protocol established by Carolyne Williamson’s laboratory, using 8 nucleotides-Unique Molecular Identifier (UMI) when possible. The targets were amplified by PCR from the viral cDNA (with or without UMI+barcode) with primers located at the Env extremities: Env-F: 5’-GAGCAGAAGACAGTGGCAATGA-3’ (from Smith et al., 2016 and Key-Rv: 5’-CCCGCGTGGCCTCCTGAATTAT-3’ (from Westfall et al., 2023 for the UMI-barcode-cDNAs or SHIV-R: 5’-CCCTGATTGTATTTCTGTCCCTCAC-3’ (from Pauthner et al., 2019 for the non-UMI-barcode-cDNAs. All those PCR primers contained secondary barcodes for sample multiplexing and were purchased from Integrated DNA Technologies (San Diego, CA). This second-strand cDNA synthesis was performed with the PrimeStar GXL PCR reaction mixture (Takara #R051A): a 50uL reaction including 9.4uL of purified cDNA, 1uL PrimeStar GXL, 10uL 5x buffer, 4 uL dNTP mix, and 1.25uL of each primer at 10 uM. The cycles program was: 1 cycle of 98°C for 2 min; 31 cycles of denaturation at 98°C for 10 s, annealing at 60°C for 15 s, extension at 68°C for 3 min 15 s, and a final extension at 68°C for 7 min. The reaction was then spiked with a 10uL-mixture containing: 1uL PrimeStar GXL, 2uL 5x buffer, 4uL dNTP mix, and 1.25uL of each primer at 10 uM. This heteroduplex-resolution reaction consists of a single cycle of 98°C for 2 min, 60°C for 15 s and 68°C for 10min. PCR amplicons were checked and measured via TapeStation using the DNA analysis High Sensitivity D5000 tape and reagents (Agilent Technologies #5067-5592 and #5067-5593) on the Tapestation 4200 (Agilent Technologies). For PCR products with concentration above 10 ng/uL, the PCR was repeated with diluted cDNA.

They were then pooled into a library and sent to the UCI Genomics Research and Technology Hub, for ligation-based library preparation and sequencing. The sequencing was performed on the Revio instrument, with a plate concentration of 300pM and a 30h movie length.

The analysis was performed as followed. First step was the demultiplexing and consensus calling. The SHIV-envAMP pipeline takes PacBio HiFi by-strand CCS reads and runs them through two stages: demultiplexing, then consensus calling. Each read has asymmetric primer pairs at both ends, which must be accounted for by PacBio’s Lima barcode demultiplexing package (Pacific Biosciences, n.d.-a: https://github.com/PacificBiosciences/barcoding). Samples with 8-bp UMI sitting just inside the reverse primer. Stage 1 runs lima --isoseq --peek-guess to match the outer forward/reverse barcode pair and tag each read with a read-group identifier (notated rg_id) for one amplicon-pool sample. Stage 2 splits on UMI presence. idx6+UMI libraries go to PORPIDpipeline (Murrell Group, 2025: https://github.com/MurrellGroup/PORPIDpipeline) (Bezanson et al., 2017)(Mölder et al., 2021) for UMI-deduplicated consensus calling. UMI-free libraries go to PacBio’s pbAA (Pacific Biosciences, n.d.-b: https://github.com/PacificBiosciences/pbAA) for guide-based clustering and consensus using relaxed options --min-cluster-frequency 0.01 --min-cluster-read-count 5. Both paths in stage 2 are merged for continuity. Each output is one consensus FASTA per sample, ready for ORF extraction and alignment. Second step was the frame detection and ORF extraction. Consensus sequences are passed to a reading frame detection script, which detects the Env reading frame using gp120 inner-domain anchor WVTVYYG and extracts the canonical ORF from ATG to the stop codon. From there, an Env domain checker then runs a tiered 18-motif panel against each translated protein. The motifs cover the signal peptide through LLP-1, and the cytoplasmic tail, and each one anchors a known structural element rather than a statistical hotspot to avoid selection bias. Third step was the alignment classification. The sequences were then aligned running *minimap2 -x asm20* (Li, 2018) to assign each consensus to one of three parental references (CH505, SF162p3, T250-4). A filter then retains the top 100 highest-support consensuses per sample, ranked by UMI family size (fs), to keep the pixel plot at an acceptable size while keeping dominant variants of interest visible. MSAs were then created using MAFFT (Katoh & Standley, 2013). The strategy depends on input size: E-INS-i for ≤200 sequences, *--auto* for 201–2000, and FFT-NS-2 above that. A configurable regex keeps recombinant pools out of the flat alignment. PAL2NAL (Suyama et al., 2006) is then used to back-translate the protein alignment to a codon-aware nucleotide alignment. Alignments were validated through tview (Sincomb, 2026a: https://github.com/tmsincomb/tpixel) and presented using tpixel (Sincomb, 2026b: https://github.com/tmsincomb/tview).

### SHIV Env Identification using Single Genome Sequencing (SGS)

SGS of SHIV 3’ env were performed as described (Keele et al., 2006)(Li et al., 2016). Newly synthetized cDNA were serially diluted in 96-well plates (Eppendorf #J187596G-1505) to identify the limiting dilution for which PCR reactions would be 30% positive. This dilution translates to the isolation of single cDNA molecules, as per Poisson law. Titration and subsequent Single Genome Amplicons (SGA) were generated with nested PCR: a first round using primers SIVmac251.Int.F1 (5’-ATGAATTTTAAAAGAAGGGGAGGAA-3’) and SIVmac251.R.R1 (same as the RT-PCR primer), and a second round using primers SIVmac766. Int. F9 (5’-TAACATGATCACTACAGAACAAG-3’) and SIVmac766. R. R2 (5’-TTTATTGAAGAGGGCTTTAAGCAAGCAAGC-3’). PCR reaction mix was made of: 1x PCR buffer, 2 mM MgSO4, 0.2 mM dNTP (Invitrogen #R0193), 0.2 μM each primer, and 0.5 units/μl Platinum Taq High Fidelity polymerase in a 50-μl reaction (Invitrogen # 11304102). PCR reaction program was: 1 cycle of 94°C for 2 min; 37 or 45 cycles of denaturation at 94°C for 15 s, annealing at 55°C for 30 s, extension at 68°C for 5 min 30 s, and a final extension at 68°C for 7 min.

The SGS was performed using the MiSeq System from Illumina. The 5kB-long amplicons were preliminarily fragmented into 300pb fragments and tagged using the Tagment DNA enzyme and buffer kit (Illumina #20034198). Each amplicon deriving from a single cDNA molecule was then indexed with Nextera indexes, enriched with an additional PCR and loaded onto the MiSeq instrument for additive sequencing. Analysis consisted in mapping of the 300bp fragments to each of the 3 SHIV Env references using Geneious 2023.2.1.

### Plasma microneutralization assay

Plasma ID_80_ against the SHIVs was measured via microneutralization assays, due to SHIV volume limitations. The plasmas were serially diluted with complete DMEM for a final volume of 20 µL per dilutions and then incubated with an equal 20 µL volume of SHIV(s) in a 384-well white plate (Corning #3570) for 1 hour at 37 °C. TZM-bl cells were diluted to 150,000 cells/ml and added at 20 µL per well for a final count of 3,000 cells/well. After 72 hours of incubation at 37 °C, the culture media was gently aspirated and 15 µL cell culture lysis reagent per well (Promega #E153A) was added. The plate was incubated for 15 minutes with gentle agitation before the addition of 10 µL luciferase assay substrate (Promega #E151A) and then read for luminescence (Biotek Synergy H1) immediately.

## ACKNOWLEDGMENTS

We thank the Phillippe Foundation for the financial support to Romy Rouzeau’s postdoctoral fellowship. We thank the Shaw laboratory, for their warm welcome to Romy Rouzeau and her training on sequencing using the Illumina platform, particularly George M. Shaw, Shuyi Wang, Hui Li and Fred Bibollet-Ruche. We thank Hayden Schmidt, Jeong Hyun Lee and Ben Blum for the scientific guidance. We thank Holly Janes at the Fred Hutchinson Cancer Center for great discussion and guidance on the Protective Titer calculations. We thank Amelia Mosley, Elizabeth Lampley and Mark Geels for the program management and all the support to achieve completion of this project. We thank the Wisconsin National Primate Research Center, particularly Kimberly Weisgrau, Eva Rakasz and Jessica Furlott for their outstanding work. We thank the Genomics Core Facility at Scripps Research (La Jolla, CA, USA), particularly Jessica Ledesma and Steven Head, for their support in Illumina deep sequencing. IAVI’s work is made possible by generous support from many funders (full list available at iavi.org). This study was made possible by the support of the American People through the former United States Agency for International Development (USAID) and the US President’s Emergency Plan for AIDS Relief (PEPFAR) (grant No. AID-OAA-A-16-00032). The contents are the responsibility of IAVI and do not necessarily reflect the views of PEPFAR or the U.S. Government. Research reported in this publication was also supported by the National Institute of Allergy and Infectious Diseases of the National Institutes of Health. The content is solely the responsibility of the authors and does not necessarily represent the official views of the National Institutes of Health. Funding: R01-AI197997 (G.M.S.).

---

**Figure S1:**
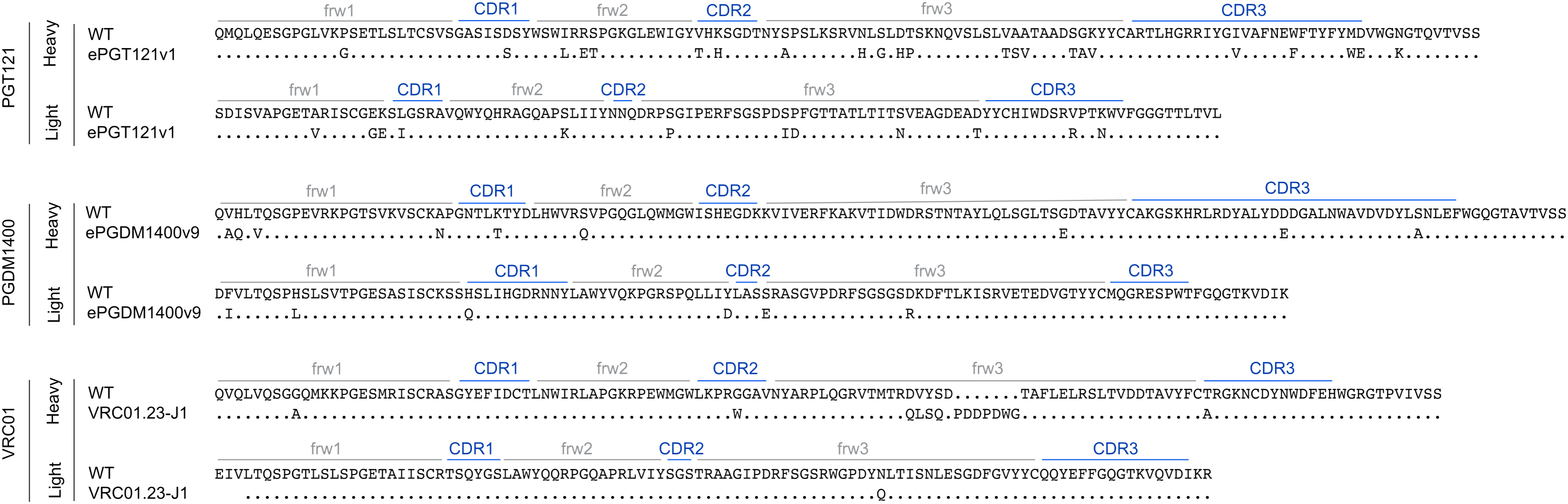
ePGT121v1, ePGDM1400v9 and VRC01.23-J1 variable sequences. Alignment of WT and engineered bnAb variable region amino acid sequences. Framework (frw) regions are annotated in grey and complementary-determining regions (CDR) in blue.

**Figure S2:**
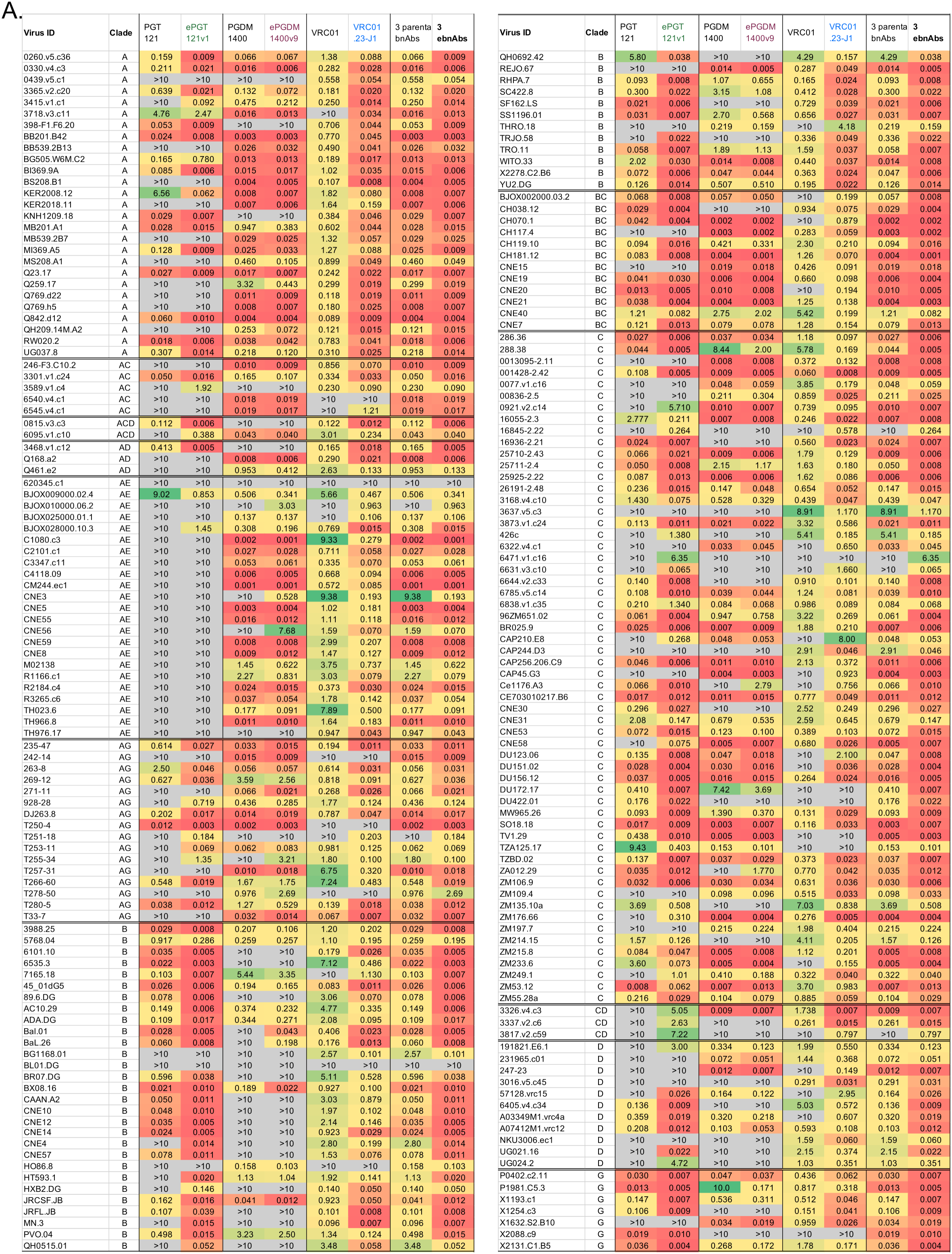
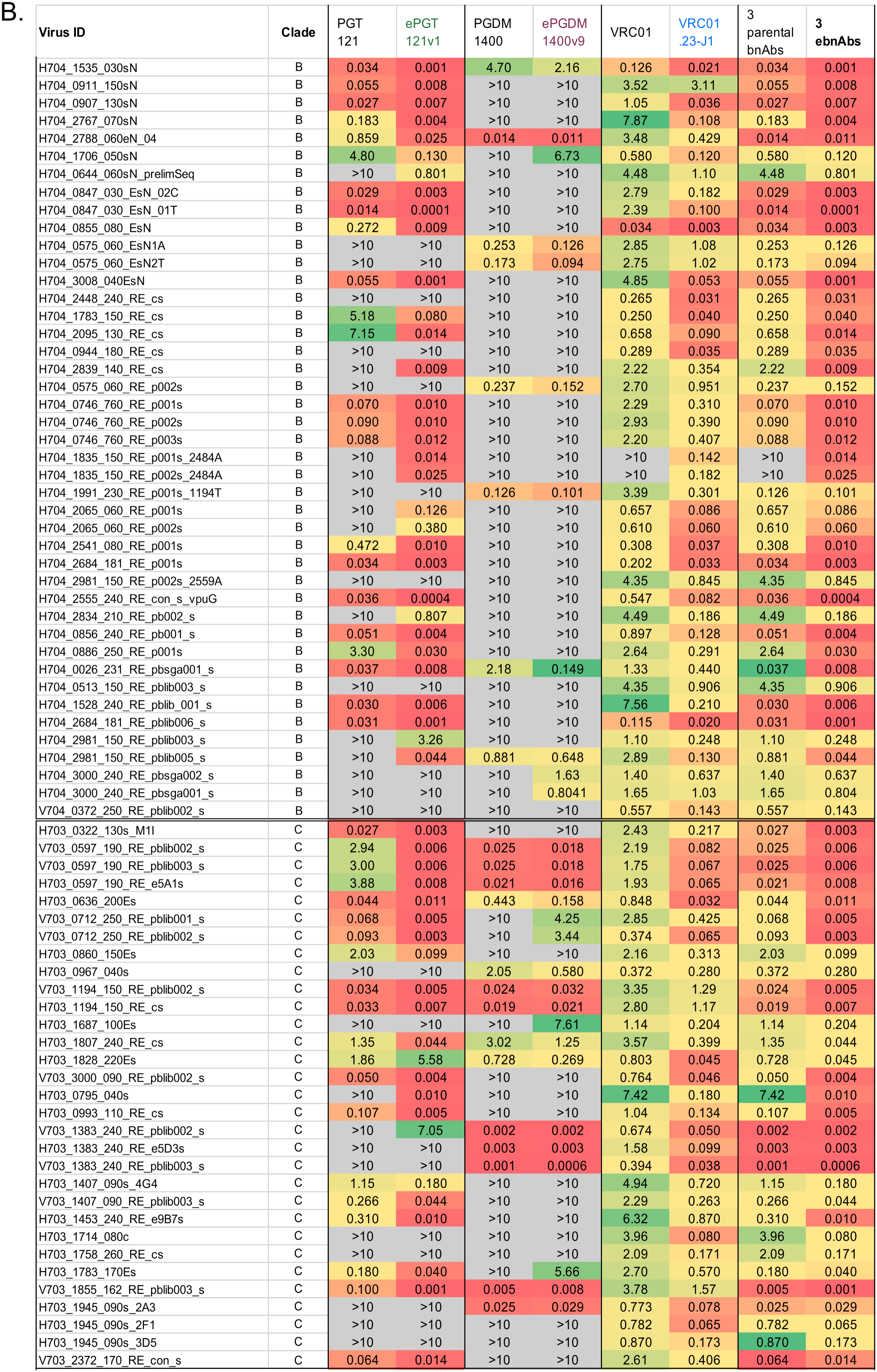
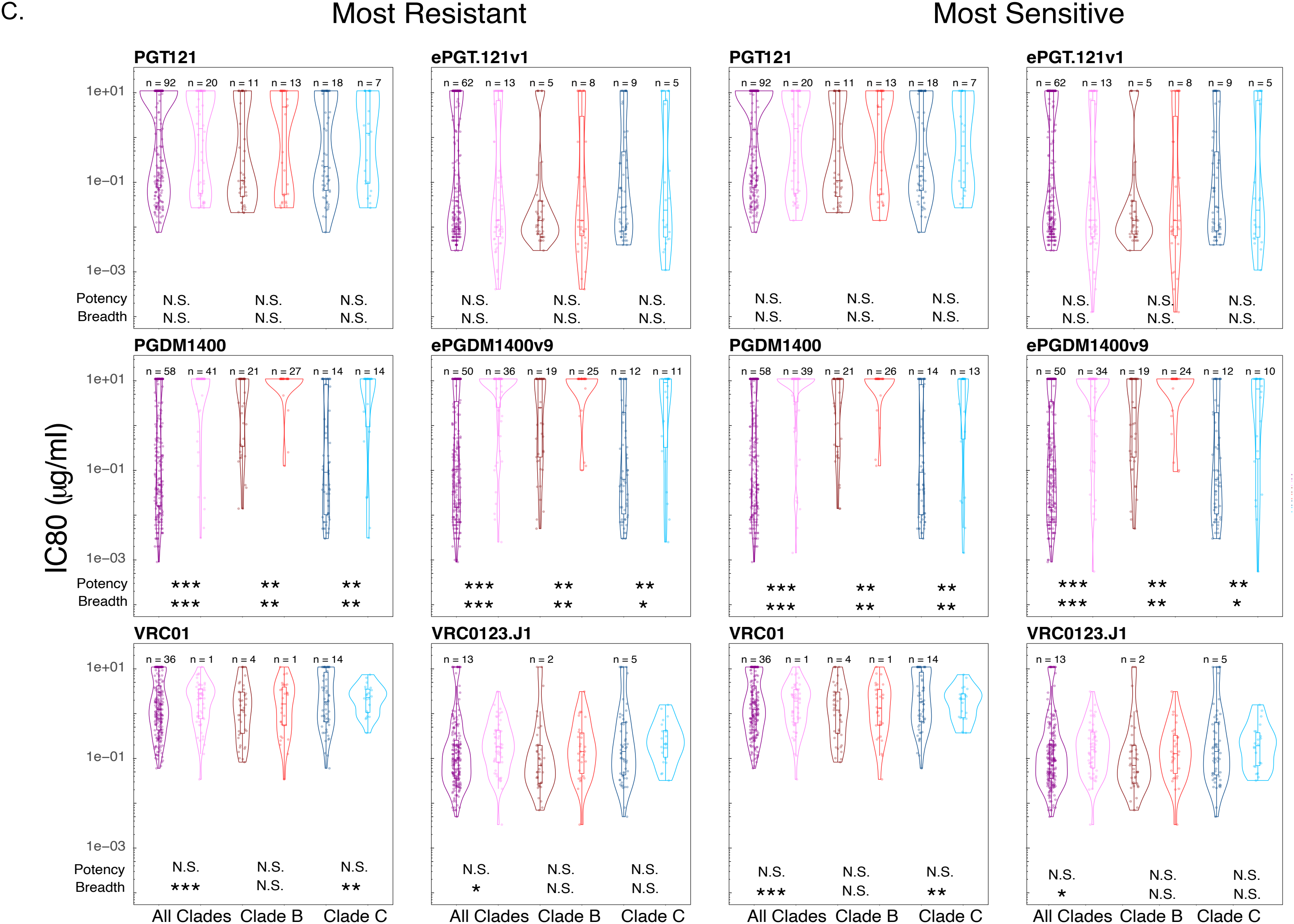
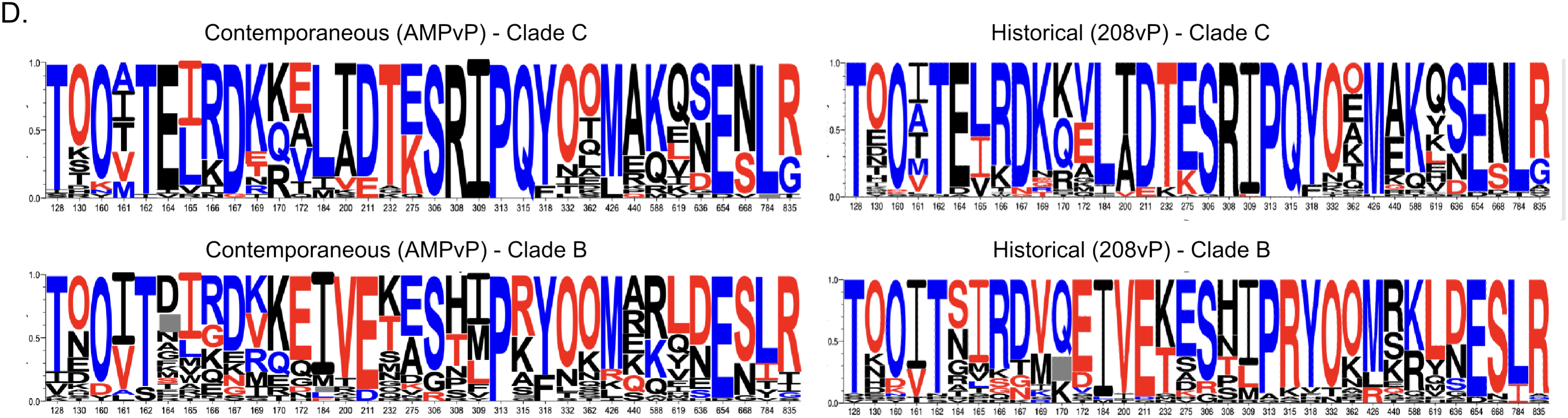
Neutralization IC_80_ of the parental and engineered bnAbs and Env signature. A. Neutralization IC_80_ of the parental and engineered bnAbs against the historical cross-clade large 208vP. B. Neutralization IC_80_ of the parental and engineered bnAbs against the contemporaneous AMP viruses clade B (isolated from participants of the immunization arms), and clade C (from placebo arms). C. Distribution of the 3 parental and 3 ebnAbs IC_80_ (μg/mL), against historical Env (208vP) and contemporaneous Ens (AMPvP). When several viruses were isolated from the same individual, to make sure that a single Env per person were considerde in each statistical test, either the most sensitive (Most Sensitive, left panels), or the most resistant (Most Resistant, right panels) Env per individual were considered. For each virus panel (all clades, clade B or clade C), the historical viruses (208vP) are the left box while contemporaneous viruses (AMP) are the right box. Statistical differences between median IC_80_ (upper p-value) were calculated with a Wilcoxon test, while those of breadths (bottom p-value) with a Fisher test. N.S. p> 0.5, *p<0.1, **p<0.01, ***p<0.001 The threshold considered for the neutralization breadth is 10 μg/mL, and the number of non responders (>10 μg/mL) is indicated above each box. D. Logoplot of all Env positions found to be associated with changes in PGDM1400 susceptibility, by clade and by virus panel. Each logo is proportional to the frequency at which the corresponding amino acid is found within the group, and color-coded red if associated to PGDM1400 resistance, blue if associated with sensitivity, and black if neither. Logo plots were created with the LANL tool AnalyzeAlign (www.hiv.lanl.gov).

**Figure S3:**
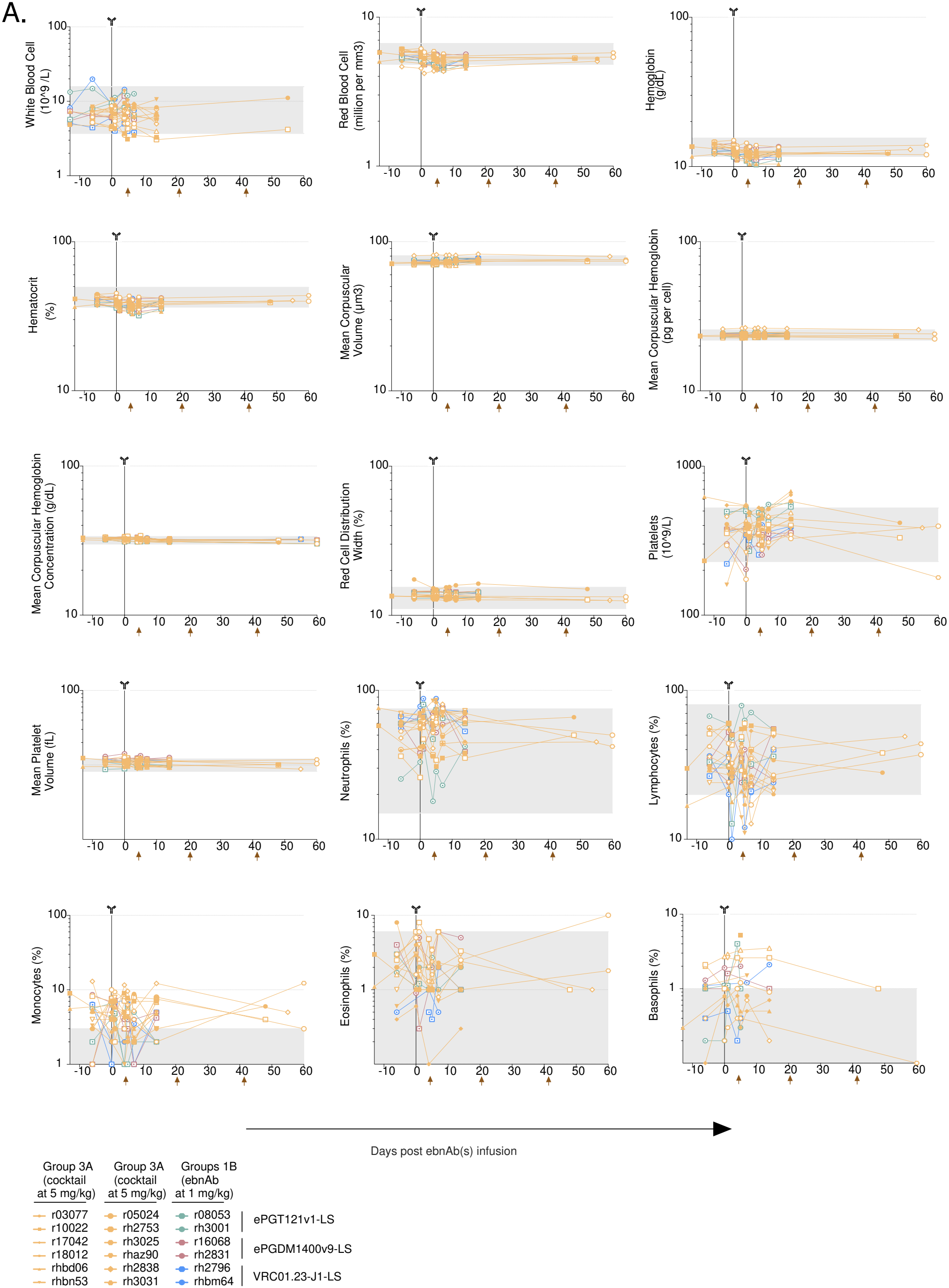
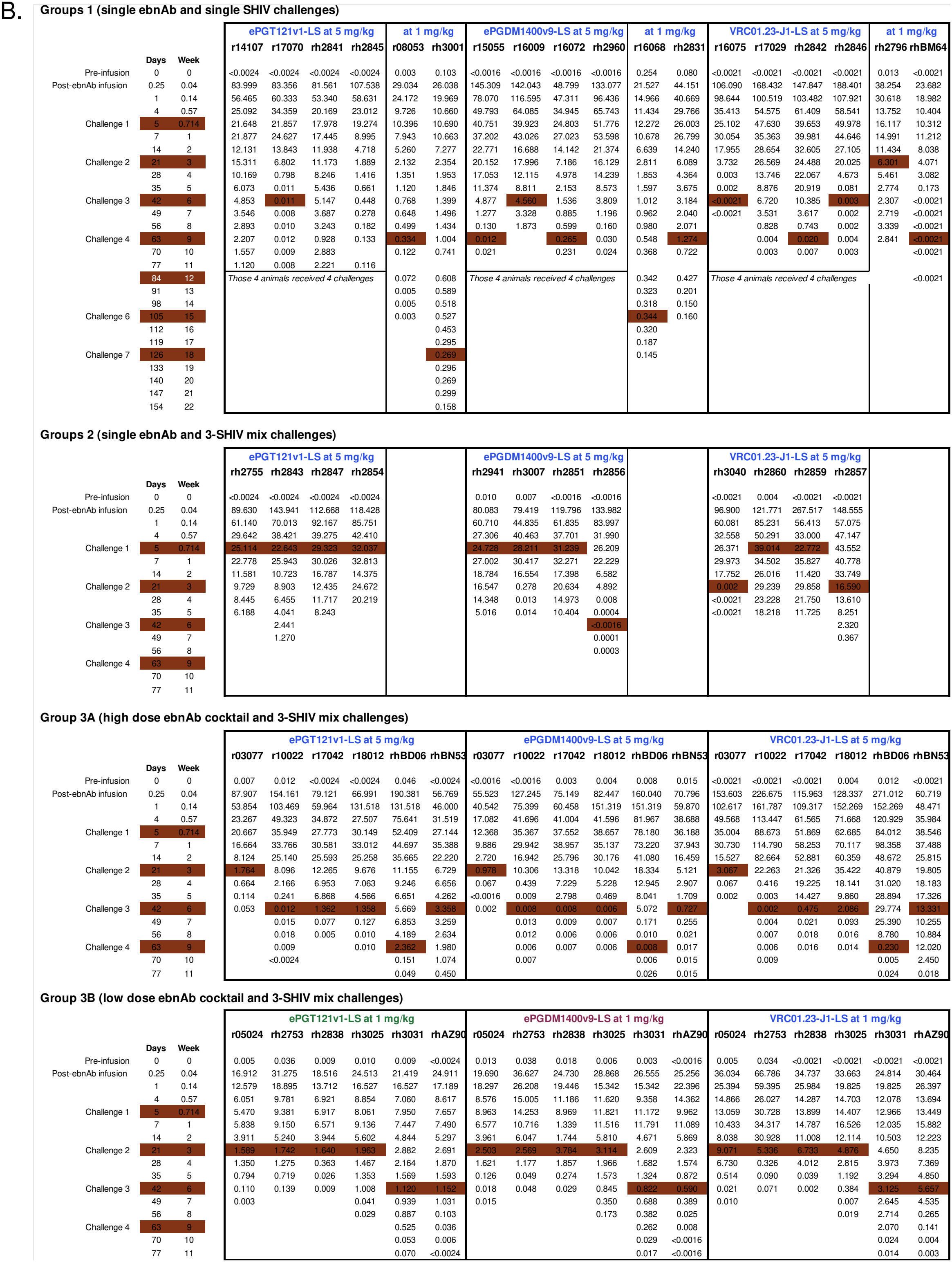
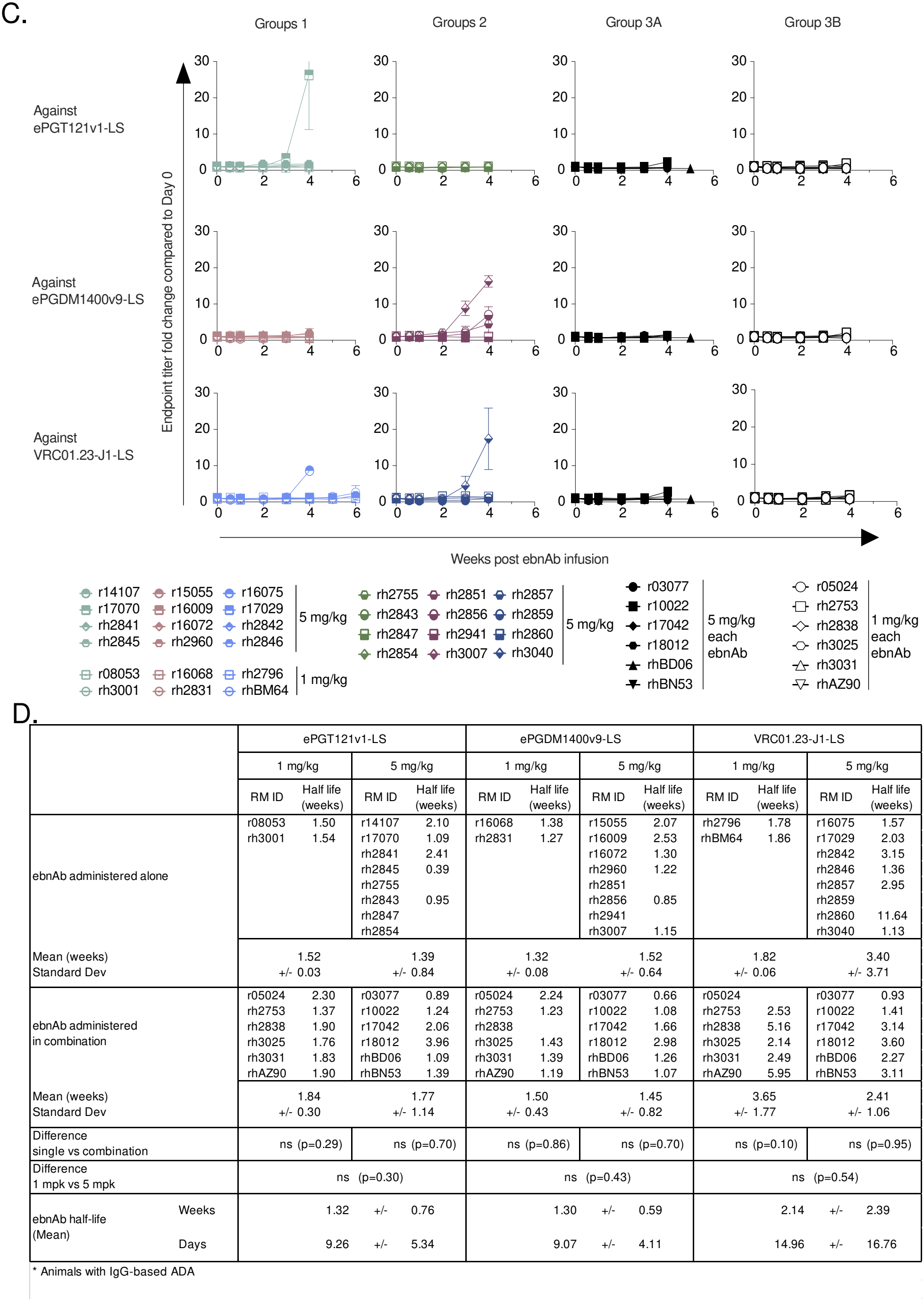
*In vivo* ebnAbs characteristics. **A.** Complete blood count for 18 animals of the study followed up for 60 days post ebnAb infusion (d0). Physiological ranges are indicated by the grey area. **B.** ebnAbs concentrations throughout time for all animals of the study, extrapolated via ELISA (Geomean of duplicates or triplicates). The values highlighted in brown correspond to challenges that seeded infection. **C.** Anti-Drug Antibody responses (ADA) following ebnAb(s) infusion. IgG-ADA was evaluated by ELISA, against the ebnAbs Fabs or Fc, separately. Results are shown in fold change endpoint titers for 5-fold the negative control signal average compared to day 0 (pre-ebnAb infusion). **D.** Half-lives of each ebnAb in each animal of the study, estimated with a 2-phases decay analysis performed with GraphPad Prism v.10.10.2. Significances for the differences between the ebnAb dose or administration singleness were calculated with GraphPad Prism using a Mann-Whitney test. Half-life from ebnAbs against which IgG-ADA was proven are indicated in blue. The animals indicated in orange correspond to a too short time study inclusion (< 5 weeks) and were excluded from the half-lives mean calculations.

**Figure S4:**
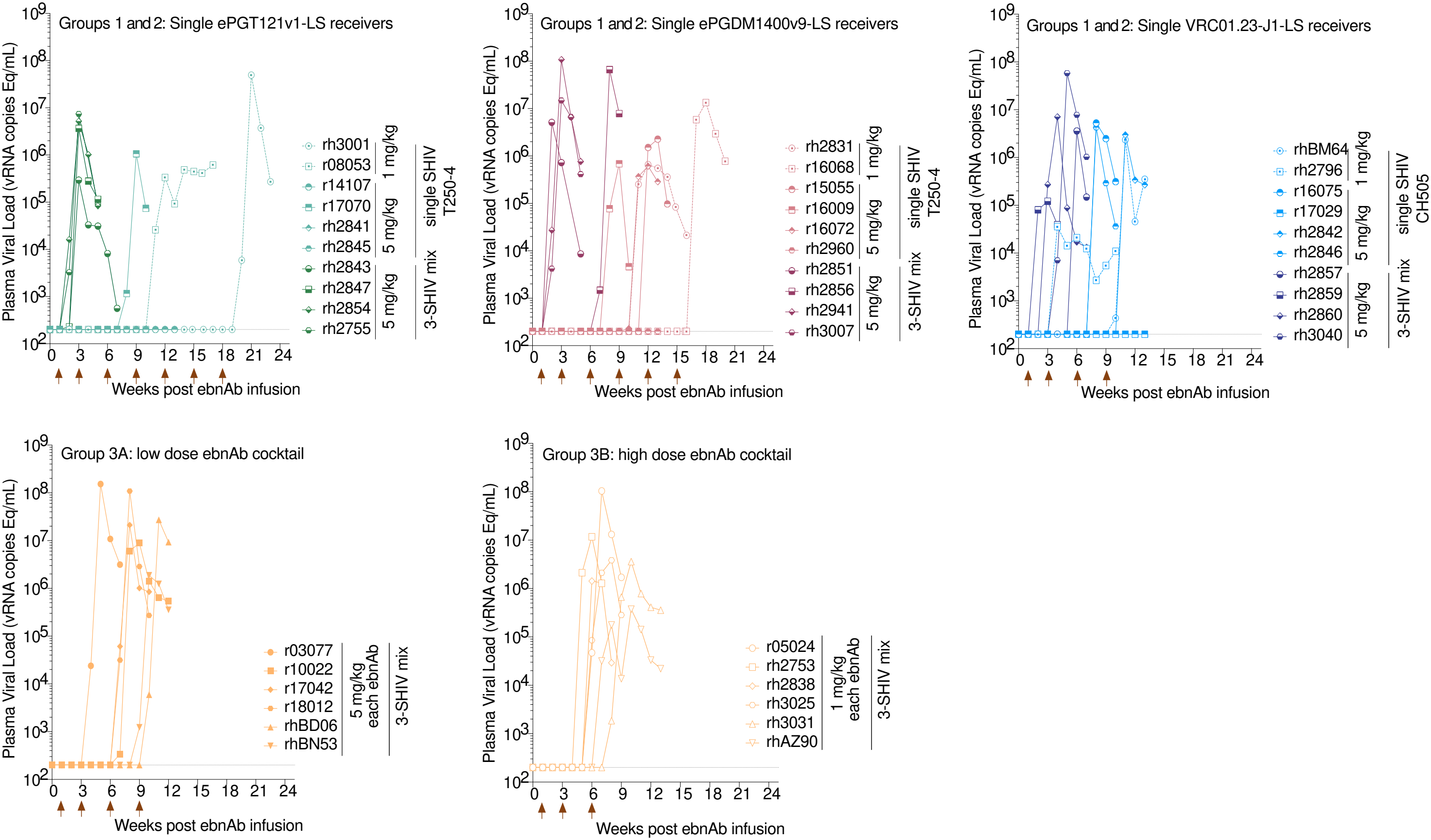
Breakthrough SHIV Viral Loads. Longitudinal Viral Loads measurements for all animals of the study, sorted by group.

**Figure S5:**
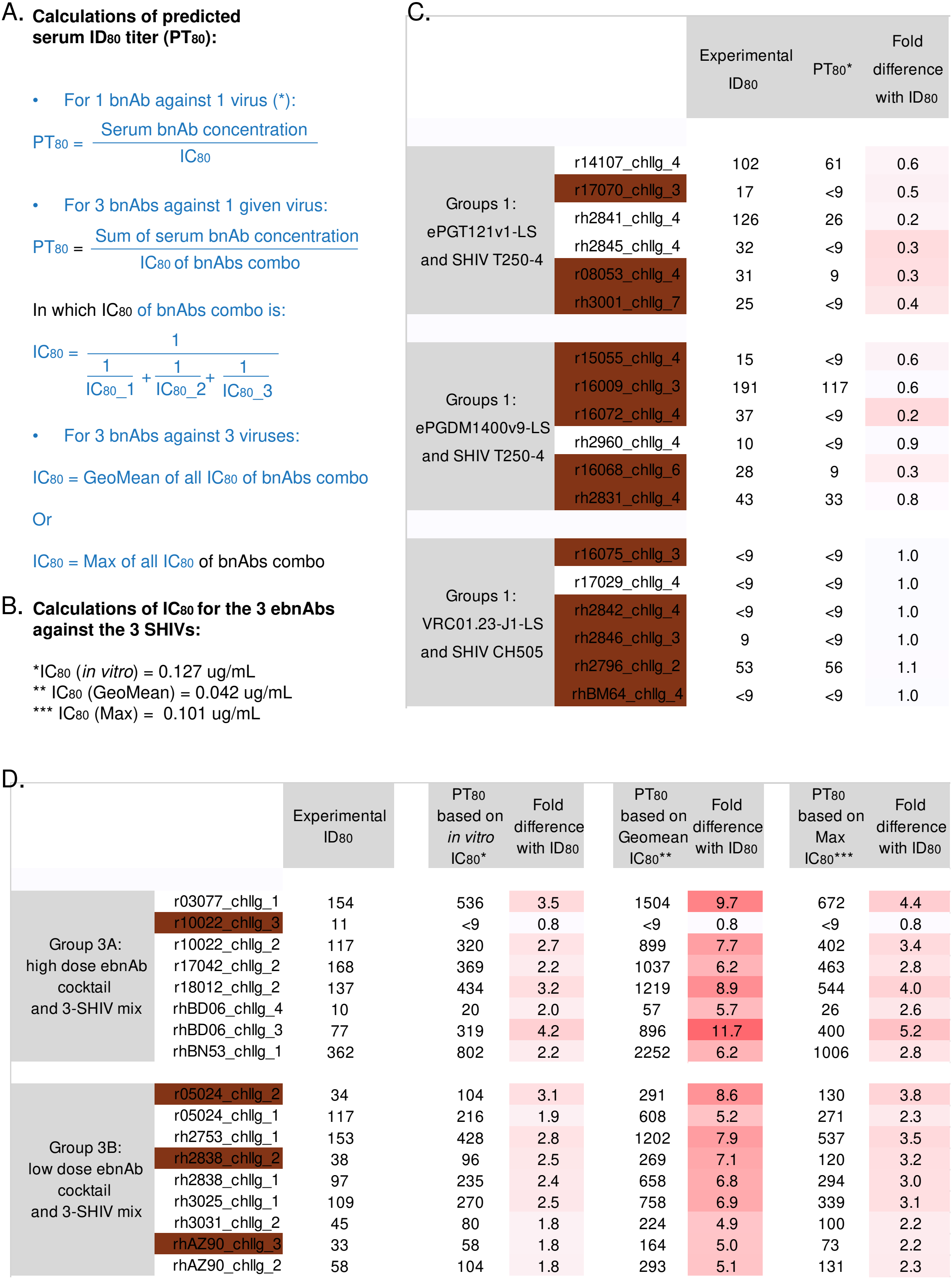
PT_80_ calculations details and comparison with experimental ID_80_ (obtained via micro-neutralization assay against the SHIVs). A. PT_80_ calculations, done based on (Kong et al., 2015) ‘s additive model. B. IC_80_ of the 3 ebnAbs against the 3 SHIVs: observed in vitro (Fig. 2) or calculated with 2 different methods (Fig. S5A). C. Comparison of calculated PT_80_ and observed ID_80_ for a subset of groups 1 sera. D. Comparison of calculated PT_80_ (from the different IC_80_ of Fig. S5B) and observed ID_80_ for a subset of group 3A and 3B sera.

**Figure S6:**
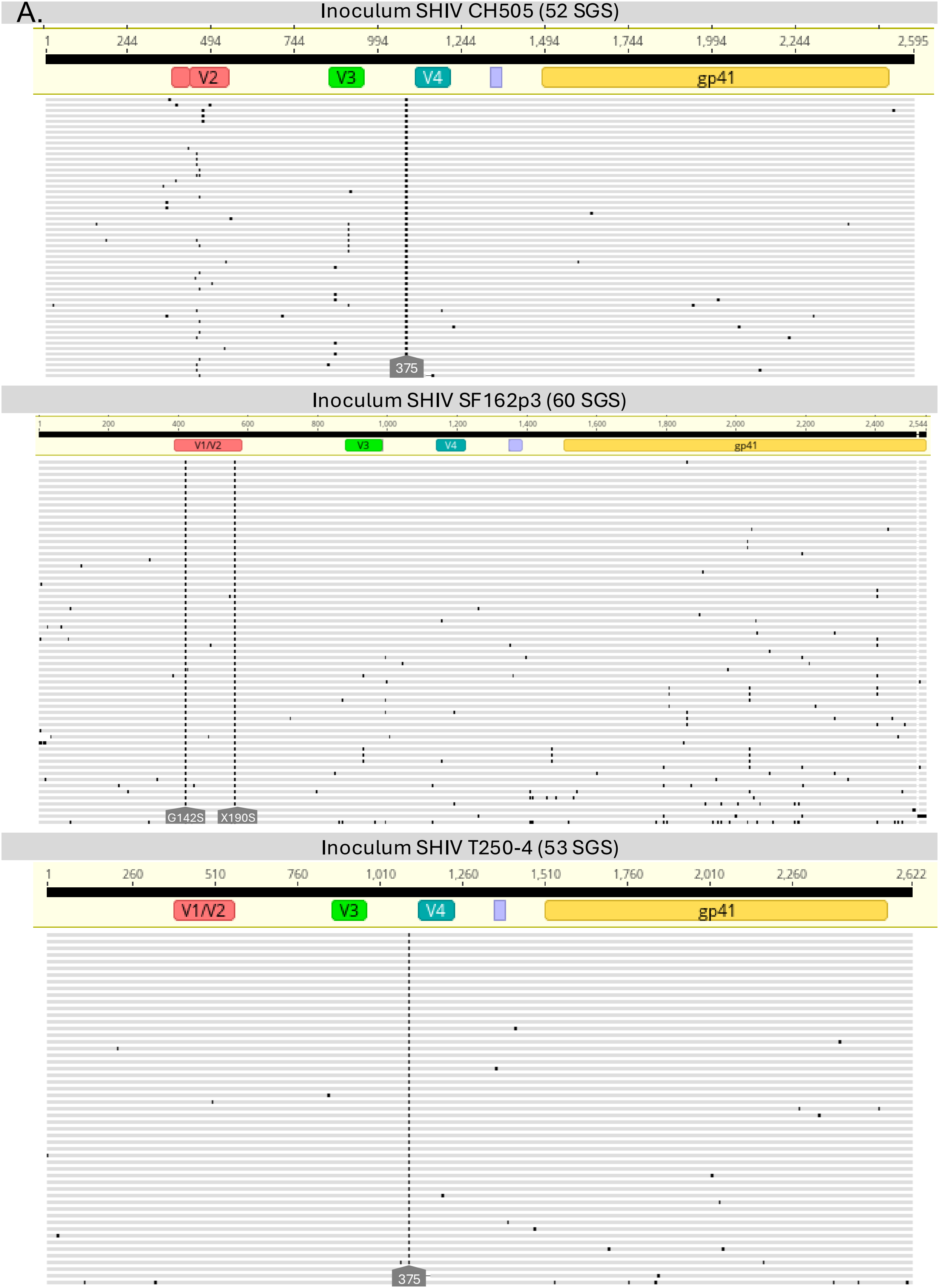
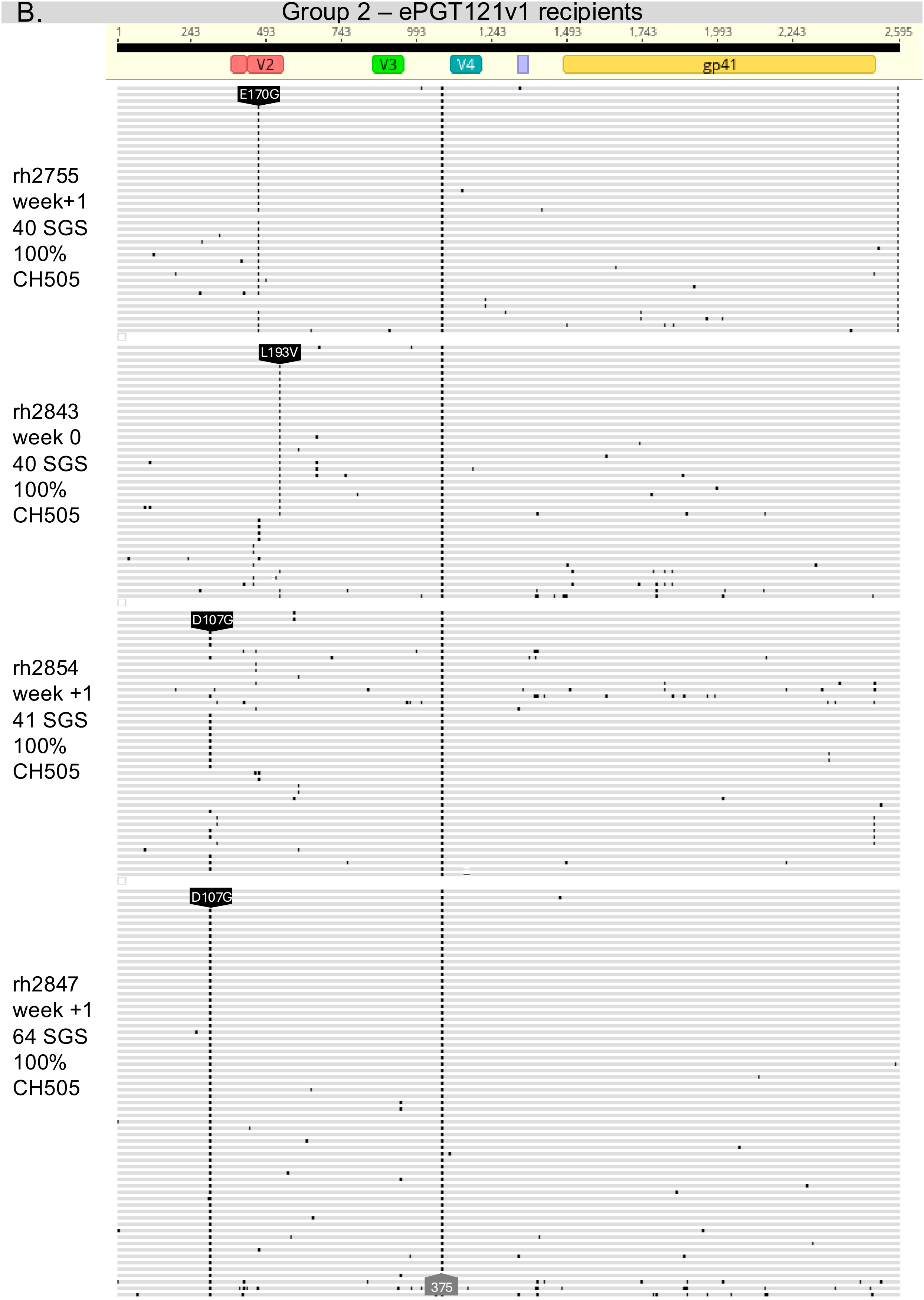
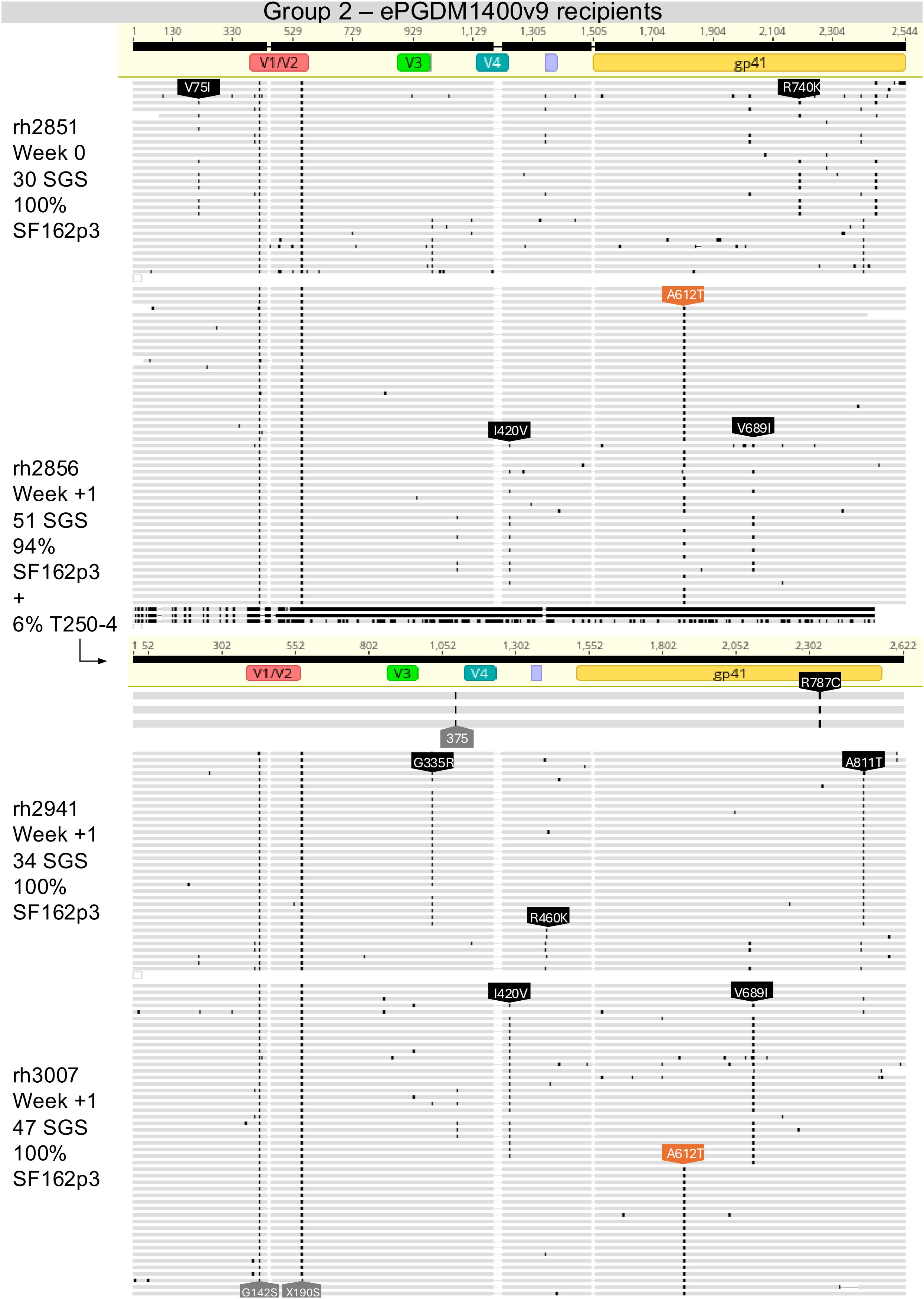
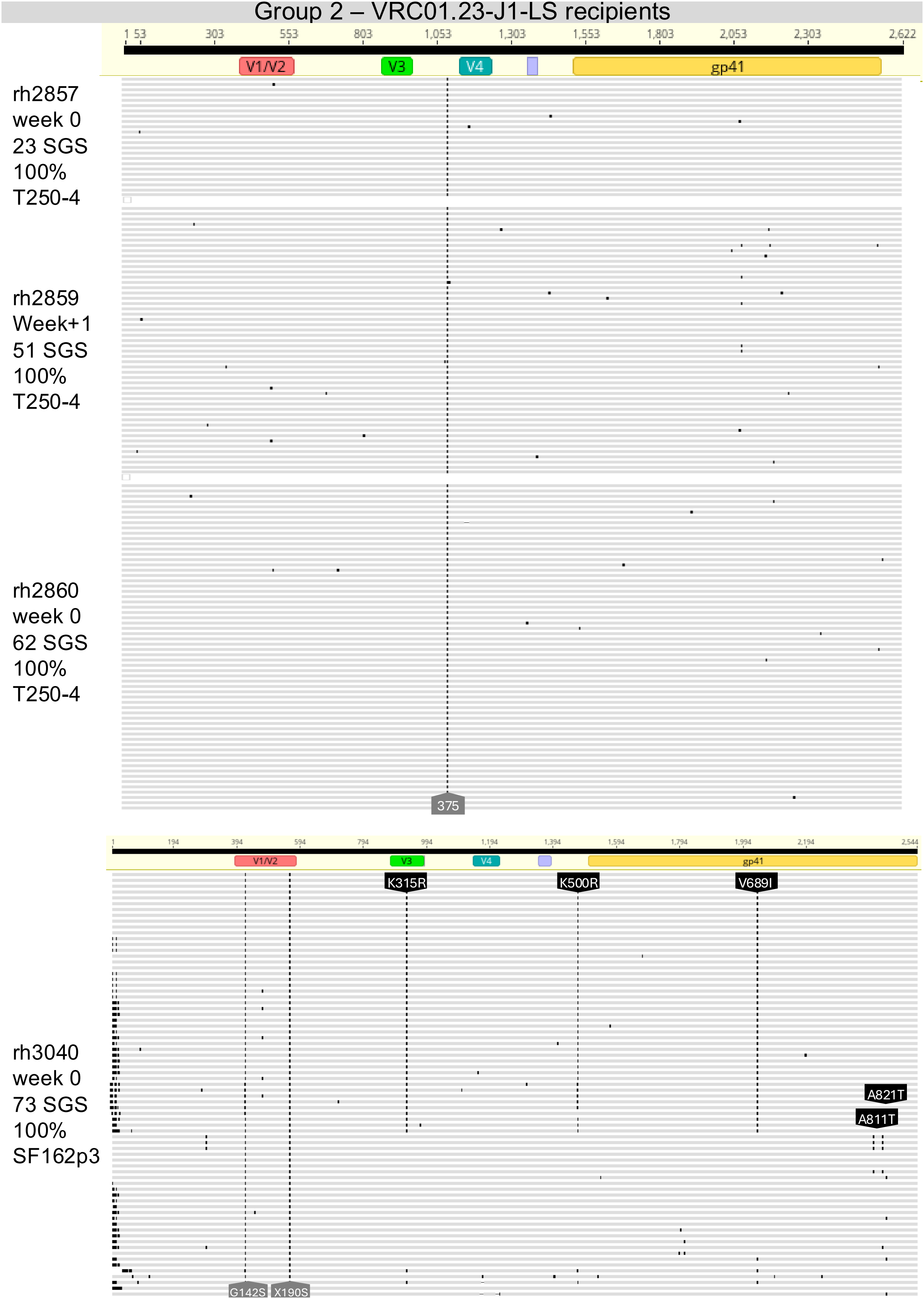
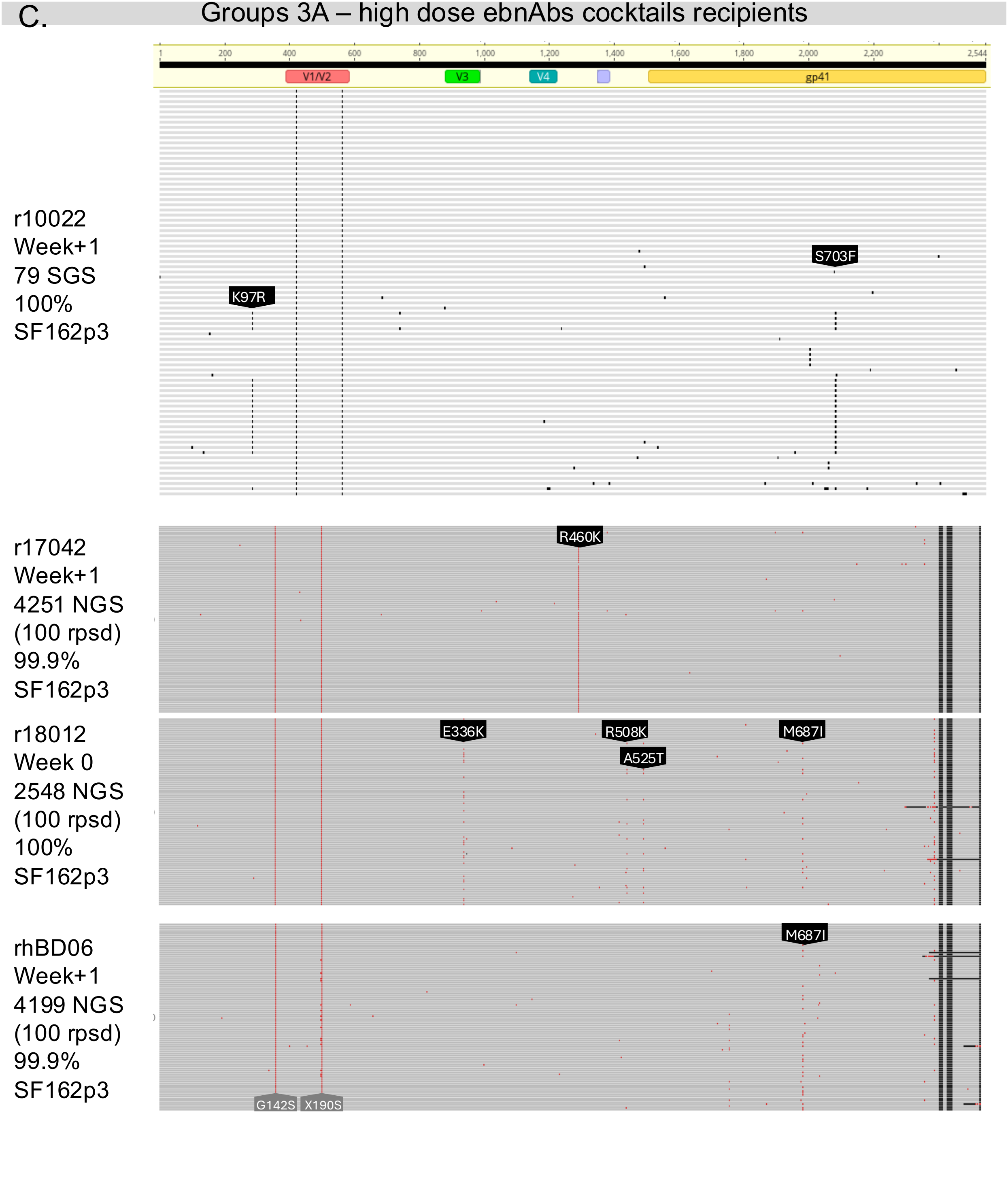
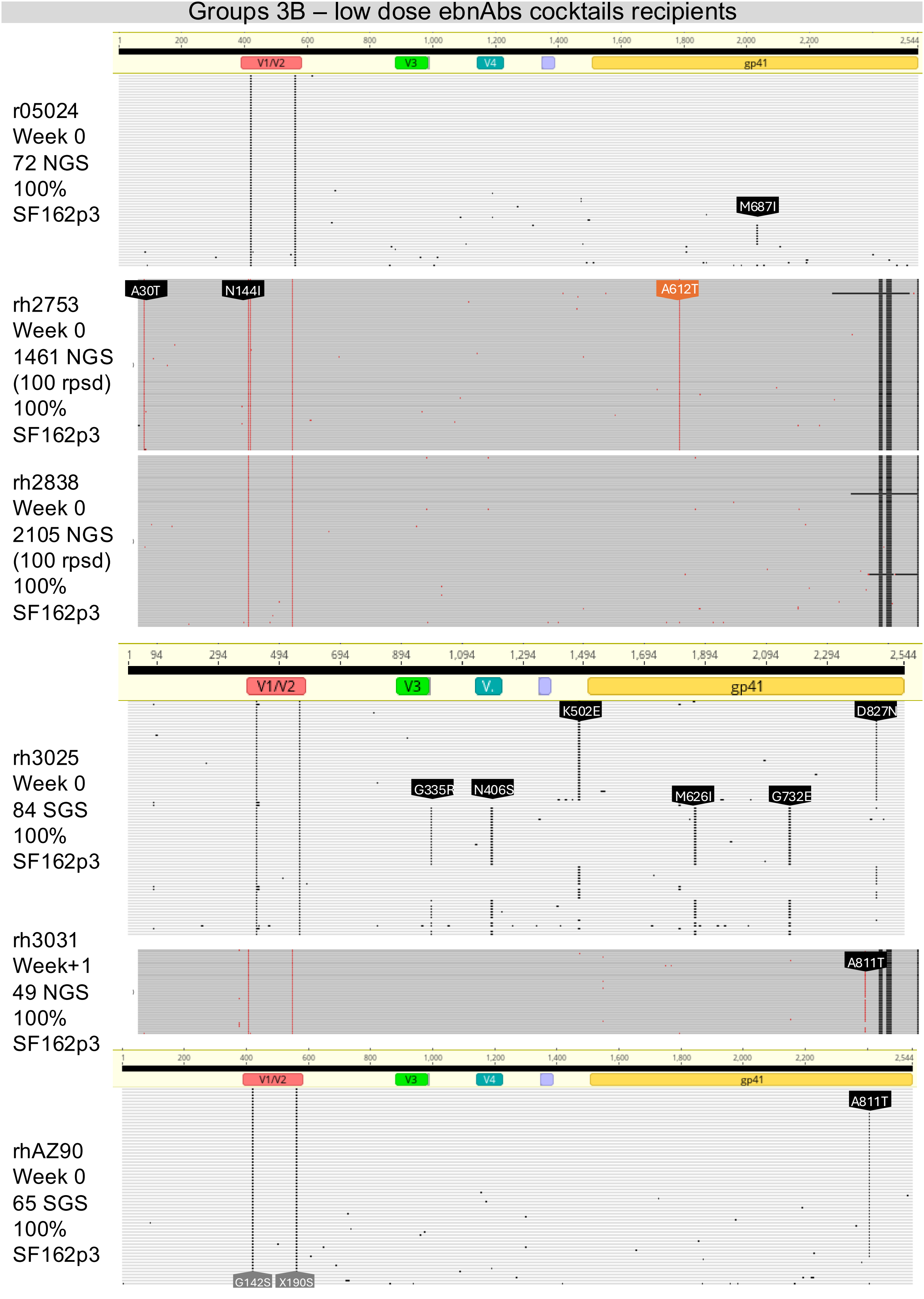
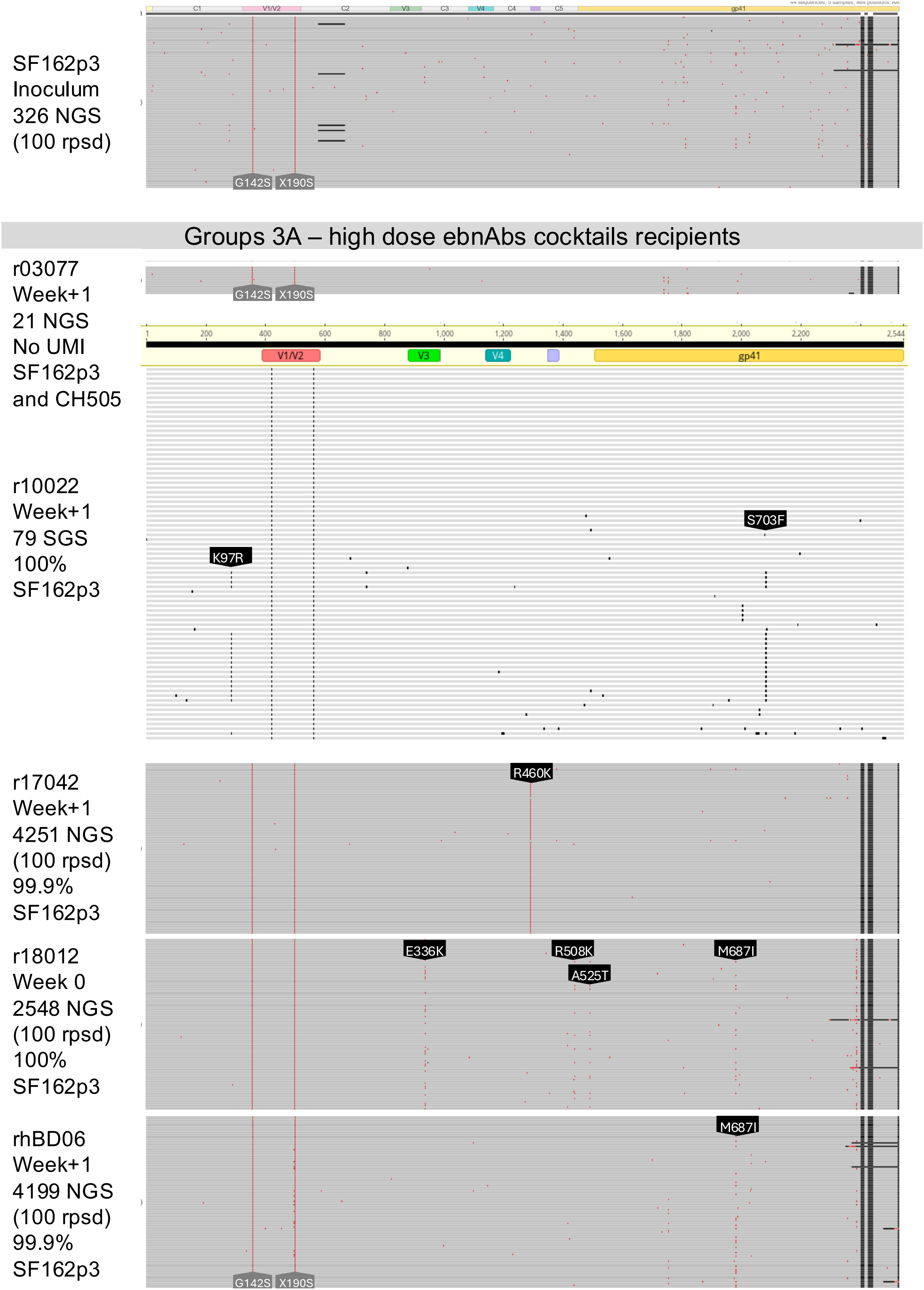
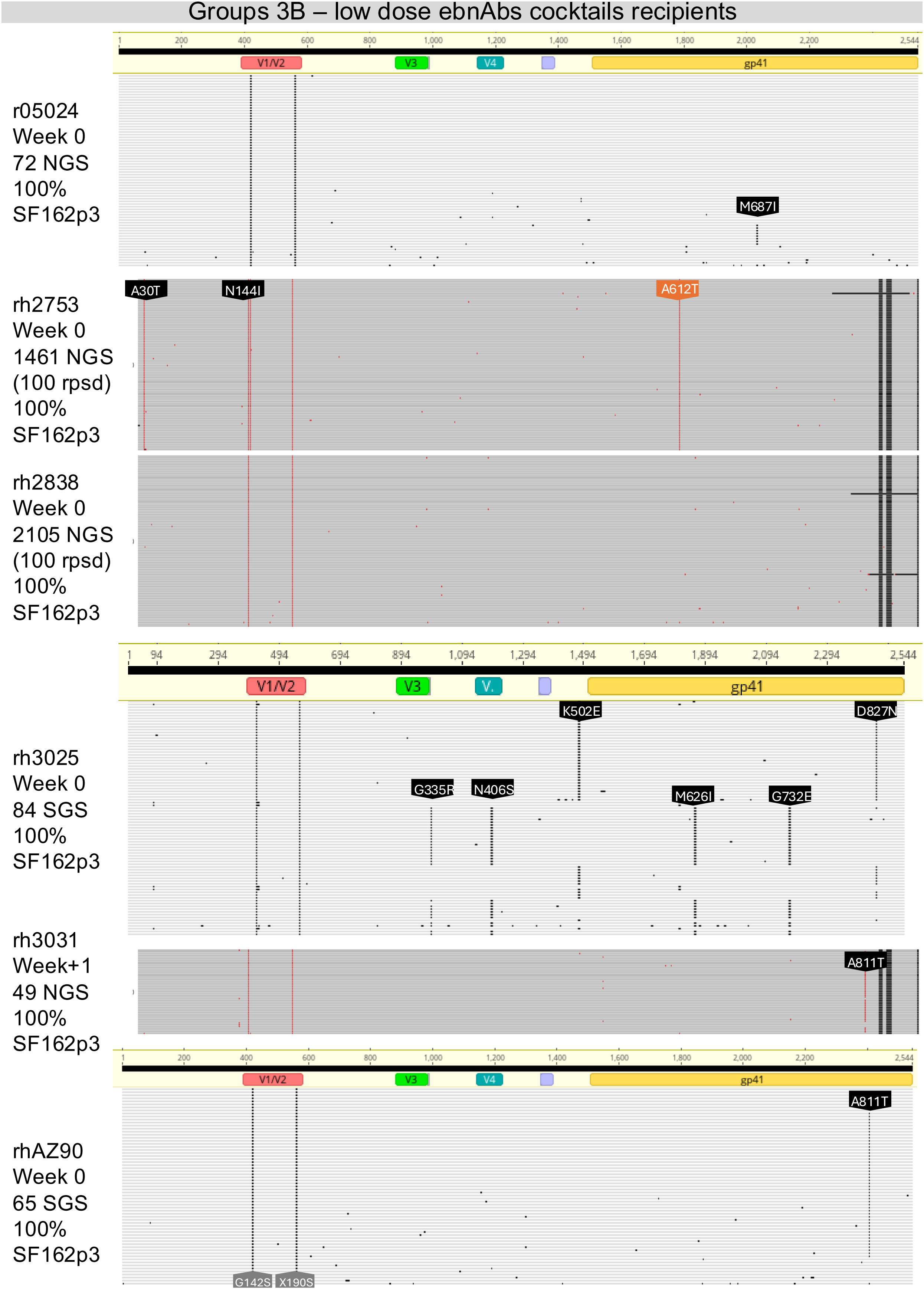
SHIV Env Multiple Sequences Alignment (MSA) of the viral population in A) the 3 SHIV inoculums, B) the groups 2 (single ebnAb and mix SHIV receivers) and C) the groups 3 (ebnAb cocktail and mix SHIV receivers) breakthrough populations. Those results are a combination of Illumina-SGS and PacBio-NGS. In black are indicated the most frequent mutations found in the seeding populations. The mutation as position 375 (dark grey) is to enhance CD4 binding and replication of the SHIV in RM (Li et al., 2016). The two mutations G142S and X190S are found in SF162p3 stock and breakthrough populations. In orange are the mutations susceptible to be associated with resistance: in the SF162p3 seeders rh2856 and rh3007: A612T may be a resistance mechanism to ePGT121v1, as 612A is known to be sensitive to PGT121 (Bricault et al., 2019)(LANL Env features compilation).

**Figure S7:**
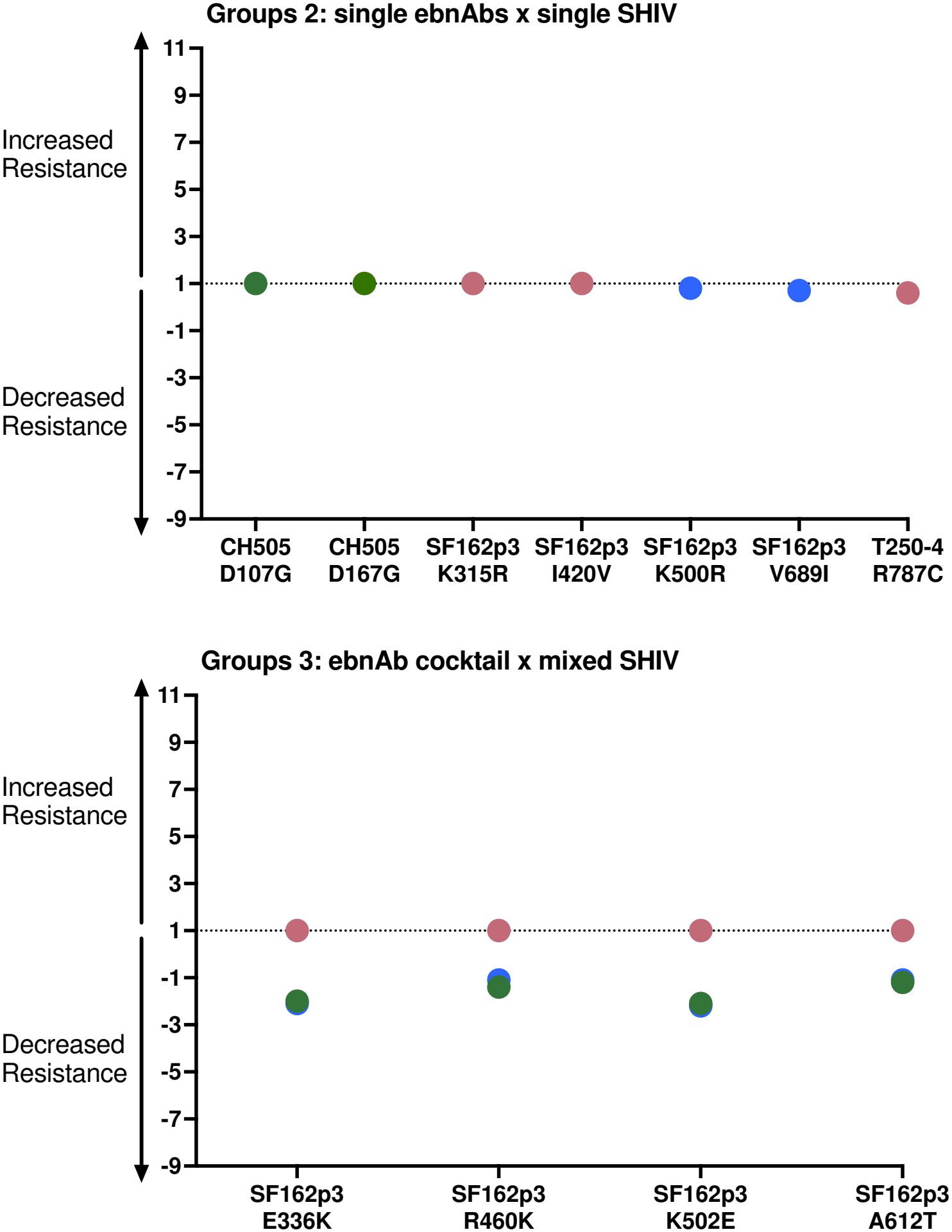
Fold change IC_50_ (ug/mL) in the ebnAbs neutralization of a selection of SHIV Env variants. That selection of variants was made based on the location in the bnAb signatures, or whether it belongs to a SHIV population that was not expected to seed, or whether it was seen in several animals while not spotted in the inoculum. Those SHIV Env variants were tested against the ebnAb(s) that the animal they rose from had received: green for ePGT121v1, pink for ePGDM1400v9 and blue for VRC01.23-J1.

**Figure S8:**
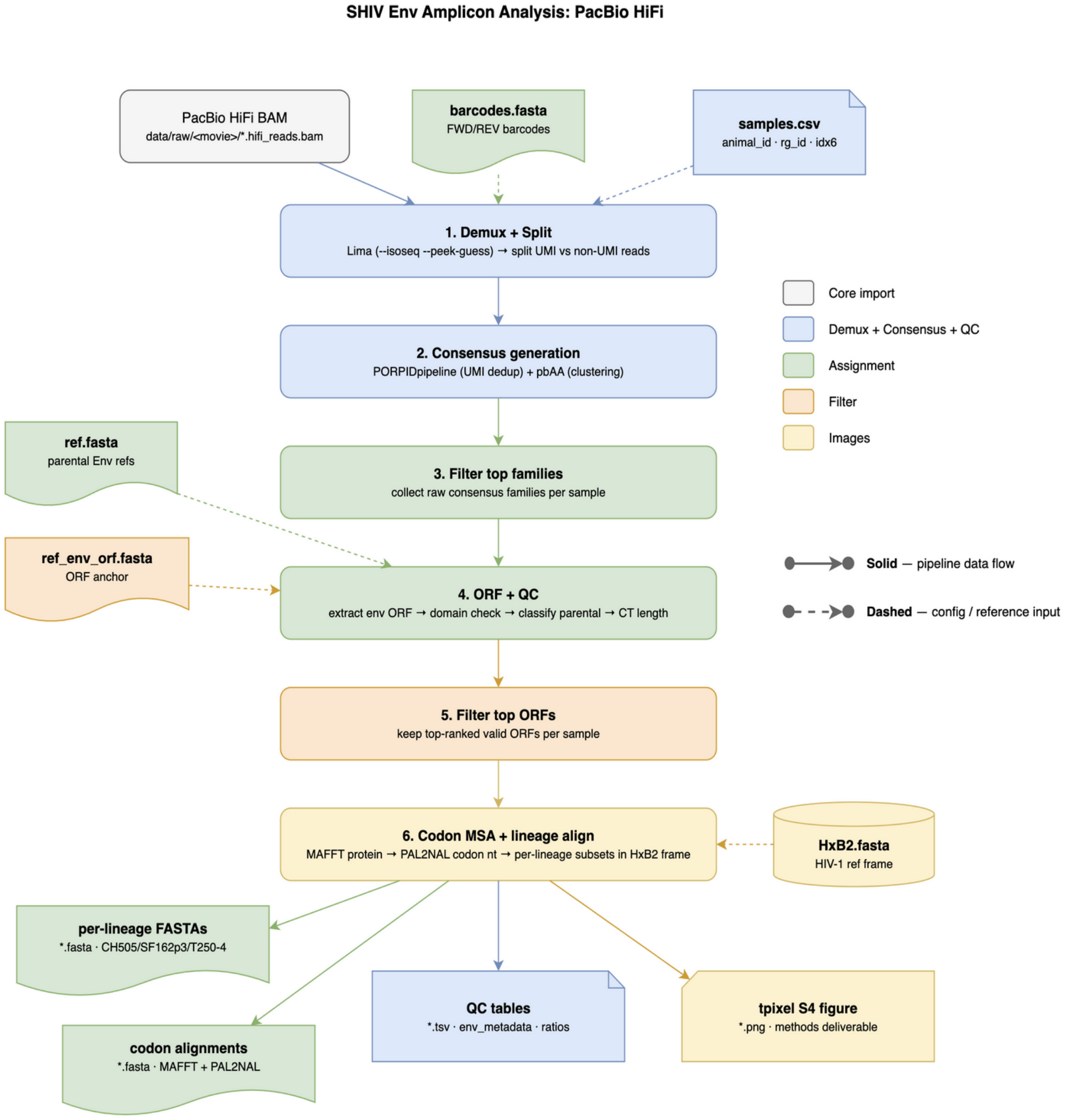
Analysis pipeline of the SHIV Env amplicon generated by PacBio-NGS. SHIV Env amplicon pipeline for PacBio HiFi reads. Six stages move raw HiFi --by-strand BAMs through to per-lineage codon alignments and QC tables. Stages 1 and 2 split and consensus the reads, where Lima (--isoseq --peek-guess) demultiplexes by FWD/REV barcode, and the idx6 tag routes each read to its consensus path, with idx6-positive reads going into PORPIDpipeline (Snakemake/Julia) for UMI deduplication, and idx6-negative reads into pbAA clustering. Stage 3 collects the resulting consensus families per sample. Stage 4 covers the Env ORF, which is extracted, then graded against Env domain motifs. Stage 5 retains only the top-ranked valid ORFs. Stage 6 does the alignment. MAFFT builds the protein MSA, PAL2NAL back-translates into codon space, and the result is framed against HxB2, then split into CH505, SF162p3, and T250-4 sub-alignments.

